# Cell type-specific decoding of microenvironmental signaling in mammalian heart regeneration

**DOI:** 10.64898/2026.12.10.773033

**Authors:** Saradha Miriyala, Eddie T. Padilla, Kathryn Berg, Dylan J. Yee, Miao Cui

## Abstract

Regeneration requires coordinated responses across diverse cell types to restore tissue structure and function. Signaling networks are essential for cellular communication, yet how they are integrated within the injury microenvironment to produce coherent tissue-level repair remains poorly understood. Here, we show that regeneration is driven by cell type–specific decoding of a shared signaling environment. Using spatial transcriptomics, we identify the injury border zone as a signaling niche that coordinates repair in regenerating neonatal mouse hearts. To systematically interrogate these signals, we develop Single-Cell REgenerative Environmental Mapping by sequencing (SCREEM-seq), which combines multicellular perturbation with single-cell transcriptomic readouts. We find that many regeneration-associated ligands elicit broad transcriptional responses across cardiac cell populations but drive distinct, cell type–specific regenerative phenotypes. Notably, immune-derived factors, including Osm, IL-17a, and Ccl24, selectively promote cardiomyocyte proliferation, suppress fibroblast activation, and enhance endothelial angiogenesis, respectively. Combinatorial delivery of these signals enhances cardiac repair in non-regenerative hearts in vivo. Together, our findings demonstrate that tissue repair emerges from coordinated, multi-lineage responses to a shared signaling landscape and establish a framework for decoding microenvironmental control of regeneration.

## Introduction

Regenerative capacity varies widely across the animal kingdom, ranging from whole-body regeneration in planaria and hydra to organ-level regeneration in zebrafish and salamanders. In mammals, robust regeneration is far more limited and is often restricted to tissues maintained by stem or progenitor cell pools, such as the intestinal epithelium, hematopoietic system, and skeletal muscle ^1–3^. These tissues support homeostatic turnover and can mount effective repair through continuous cell replacement. By contrast, many adult mammalian organs with limited stem cell activity, including the heart, most regions of the brain, and the spinal cord, have little capacity for structural or functional recovery after injury and instead undergo pathological remodeling that can further impair organ function. Even tissues with resident stem or progenitor cells often fail to heal completely after major injury. For example, skin, liver, and lung, which, although can replace lost cells to varying degrees, frequently do not fully restore normal tissue architecture and function, with scar formation being the most prominent repair outcome ^4–7^.

The limited regeneration ability in these mammalian tissues likely reflects the fact that effective tissue regeneration requires not only the production of new cells but also the coordinated integration of diverse cell types to restore tissue architecture and organ-level function. This coordination relies on the integration of cell-intrinsic programs (e.g., transcriptional regulation, epigenetic landscape, and metabolic state) with cell-extrinsic signaling networks. Following injury, tissues undergo rapid remodeling driven by cell death, immune cell infiltration, and extracellular matrix reorganization. This creates a dynamic injury microenvironment in which immune cells, stromal cells, vascular cells, and surviving parenchymal cells within the wound and surrounding tissue send and receive signals that direct how they respond to injury and consequently the tissue repair outcomes. These signals include growth factors, cytokines, and extracellular matrix-derived biomechanical cues. While many of these signaling pathways have been studied for their roles in regulating specific processes during regeneration, we lack a systems-level understanding of how complex signaling networks in the injury microenvironment are integrated across multiple cell populations to drive coordinated, tissue-level regeneration, limiting our ability to therapeutically harness these pathways.

Despite the limited regenerative capacity of many adult mammalian tissues, several organs display a remarkable but transient ability to regenerate during early life, suggesting the possibility of regenerating adult tissues by reactivating their lost regenerative potential. The neonatal heart is one such example, with injury-induced regenerative responses observed in several mammalian species, including mice^8, 9^, pigs^10, 11^, and potentially humans^12^. In mice, cardiac regenerative capacity declines within the first week after birth, transitioning from a highly regenerative state at postnatal day 1 (P1) to a non-regenerative state by P7^8, 9^. Neonatal heart regeneration occurs through the proliferation of pre-existing cardiomyocytes^8, 9^, together with coordinated responses from non-myocyte cell types, including immune activation^13–16^, transient fibroblast activation followed by resolution^17–19^, angiogenesis^13, 20–22^, and additional processes involving other supporting cell populations that continue to be uncovered ^23–25^. As such, neonatal heart regeneration provides a tractable model for studying how differentiated cells interact with their microenvironment to restore organ function after injury. Previous single-cell RNA sequencing (scRNA-seq) studies have revealed cell type-specific responses following injury and uncovered unique cell state activated during heart regeneration^26, 27^. However, how these responses are initiated, spatially organized within the tissue, and coordinated to drive successful regeneration remains poorly understood. Defining these mechanisms could inform strategies for therapeutic regeneration in patients with ischemic heart disease, which remains a leading cause of death worldwide.

Here, we sought to define how signaling networks within the injury microenvironment coordinate neonatal heart regeneration. By integrating spatial transcriptome profiling, single-cell analysis, and arrayed functional perturbations, we identify spatially organized regenerative responses that distinguish neonatal regeneration from non-regenerative remodeling and reveal the injury surrounding tissue, known as the border zone, as a key site of functional divergence, where regenerative hearts engage unique signaling interactions. We developed SCREEM-seq (Single-Cell REgenerative Environmental Mapping by sequencing), a platform for cell type-resolved functional mapping of signaling ligands in a cardiac tissue-derived culture system, to systematically interrogate the function of 14 such signals enriched in the neonatal regenerating microenvironment. Using this approach, we show that regeneration-associated signals elicit cell type-specific effects and that combinatorial targeting of these pathways enhances cardiac repair in non-regenerative hearts. This work reveals that regenerative signaling is inherently cell type-specific and combinatorial and establishes a generalizable framework for functionally decoding tissue microenvironments. Together, it provides a conceptual and experimental foundation for therapeutically reprogramming tissue repair through targeted modulation of microenvironmental signals.

## Results

### Distinct spatial injury trajectories in regenerative and non-regenerative hearts

To profile neonatal cardiac regeneration with spatiotemporal resolution, we induced myocardial infarction (MI) in regenerative P1 and nonregenerative P8 mice by permanently ligating the left anterior descending coronary artery. Following ligation, we collected their hearts at 3 and 7 days post-MI (labeled as MId3 and MId7, respectively) for spatial transcriptomic analysis using the Visium platform (Fig. 1A). As controls, we collected corresponding sham hearts that lacked the ligation. In total, we analyzed 7,516 spatial spots across nine samples, with an average of 5,590 detected genes per spot (Fig. S1A). Unsupervised clustering of spatial transcriptomes identified 13 distinct clusters (Figs. 1B, S1B). Because each spot captured mixed cell populations, these clusters represent molecularly similar spatial regions, which we term “molecular niches”^28^. Niche composition differed among sham, P1 MI (day 3), and P8 MI (days 3 and 7) hearts (Fig. 1C), reflecting distinct spatial injury responses. Notably, by MId7, P1 hearts showed niche compositions similar to sham hearts, indicating a trajectory towards transcriptional restoration to a baseline state upon active regeneration (Figs. 1C, S1C).

**Figure 1.**
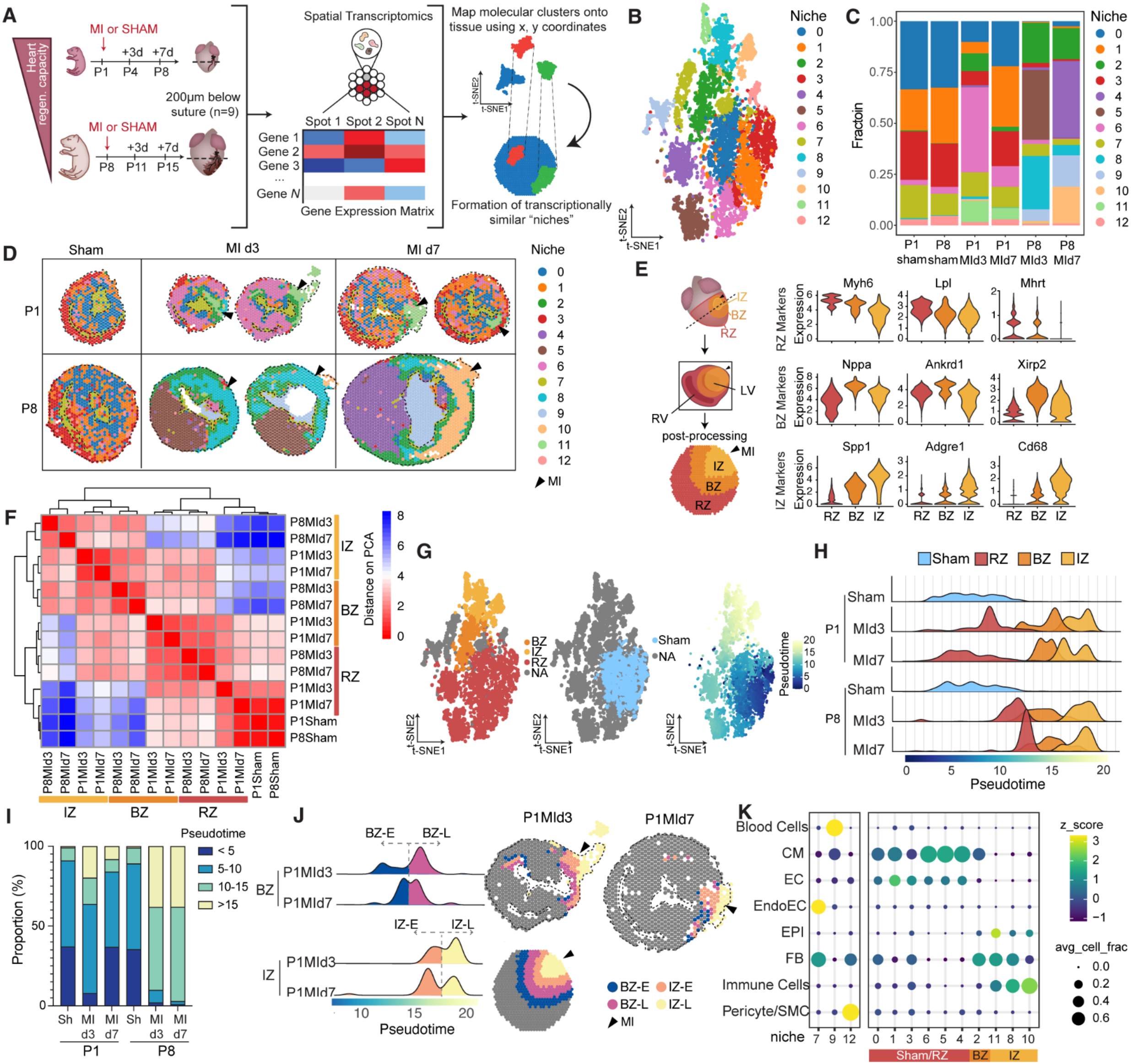
Spatially distinct transcriptomic responses to injury in neonatal regenerative and nonregenerative hearts. A. Schematics showing experimental timepoints and analysis framework of spatial transcriptomic studies on P1 and P8 hearts at day (d) 3 and d7 post MI along with sham samples. B. T-SNE plot of spatial niches from combined samples in A identified by unbiased clustering. C. Fraction of individual spatial niches across samples. D. Spatial distribution of individual niches across P1 and P8 hearts at d3 and d7 post MI with sham samples. Arrowheads denote site of injury. E. Left: schematics showing the anatomical positions of Ischemic Zone (IZ), Border Zone (BZ) and Remote Zone (RZ) in the heart after MI. Right: expression of representative marker genes for RZ, BZ, and IZ in each zone. F. PCA analysis of pseudo-bulk transcriptomes of IZ, BZ, and RZ of P1 and P8 hearts at d3 and d7 post-MI as well as corresponding P1 and P8 sham niches. Color scale represents distance on PCA, with smaller distance reflecting higher transcriptome similarity. G. tSNE plots showing identified RZ, BZ, IZ niches (left), corresponding sham niches (middle) and inferred pseudotime (right). Pseudotime analysis was done using sham niches as the start of pseudotime prediction. Niche numbers for RZ, BZ, and IZ for P1 and P8 MI hearts are shown in Figure S1 D-F. For sham hearts, niches 0, 1, and 3 were used as the equivalent of RZ/healthy tissue. Other niches are shown as N/A in grey and were not included in the pseudotime analysis. H. Distribution of IZ, BZ, and RZ niches from P1 and P8 hearts at d3 and d7 post-MI and corresponding sham niches along the predicted pseudotime. I. Proportion of IZ, BZ, and RZ niches from P1 and P8 at d3 and d7 post-MI and corresponding sham niches mapped to pseudotime at <5, 5-10, 10-15, and >15. J. Left: distribution of P1 IZ and BZ niches at d3 and d7 post-MI along the pseudotime. Niches are color coded by their mapped pseudotime states: (BZ-E and IZ-E correspond to earlier pseudotime states compared to BZ-L and IZ-L which are mapped to later pseudotime). Right: spatial distribution of IZ-E, IZ-L, BZ-E and BZ-L in P1 hearts at d3 and d7 post-MI. Schematics illustrate their radial patterning corresponding to their distance to the injury site. K. Cell type deconvolution showing cell type composition in each niche. Circle size represents averaged fraction. Color scale represents z-score of average fractions of each cell type across niches.

We mapped the 13 molecular niches onto their spatial locations in tissue sections (Fig. 1D). Niche 7, present across all samples, localized to the endocardium and expressed markers such as *Npr3* (Figs. 1D, S1B). Niche 12, detected in both sham and MI hearts, showed a scattered distribution and expressed mural cell markers (*Kcnab1*, *Myh11*). Niche 9, found in ventricular chambers of P8 hearts, expressed hemoglobin genes, consistent with blood localization (Figs. 1D, S1B). The remaining niches exhibited distinct distributions between MI and sham conditions or among spatial regions within MI hearts. Specifically, niches 0, 1, and 3 together comprise most of the myocardium tissue in sham and P1 MId7 hearts (Fig. 1D). The shared myocardial niches between sham and P1 MId7 hearts further support a transcriptional recovery in P1 hearts 7 days post-MI. Analysis of niche distribution in MI hearts identified regions that were geographically distinct based on their proximity to the ischemic injury site (Figs. 1D, S1D-F). Based on the position of the suture, we identified that niche 11 (in P1) and niches 8 and 10 (in P8) marked the infarct zone (IZ) (Fig. S1D). Niche 2 was located adjacent to the IZ niches, forming the ischemic border zone (BZ) (Fig. S1E). Niche 4 (in P1) and niches 5–6 (in P8) marked tissue remote to the injury (Fig. S1F) and therefore were deemed as the remote zone (RZ). Notably, these RZ niches are clustered separately from the corresponding sham niches (niches 0, 1, and 3) (Fig. 1B), suggesting a transcriptomic shift in the remote tissue after a localized ischemic injury. Our classification of IZ, BZ, and RZ niches was further supported by known zone-specific marker genes: inflammatory genes *Spp1*, *Adgre1*, and *Cd68* for IZ, stress markers *Nppa*, *Ankrd1*, and *Xirp2* for BZ, and cardiac structural genes *Myh6*, *Lpl*, and *Mhrt* for RZ^29^ (Fig. 1E).

Differential expression analysis between the IZ, BZ, and RZ niches from both P1 and P8 hearts identified five gene clusters exhibiting distinct spatial expression (Fig. S1G; Table S1). Gene Ontology (GO) analysis showed that extracellular matrix organization and vessel development pathways were upregulated in both the IZ and BZ (Fig. S1G), where mitochondrial and contractile programs were suppressed, consistent with localized remodeling and impaired cardiomyocyte function. Both the IZ and BZ increased the expression of genes involved in protein secretion, such as ER-to-Golgi vesicle transport, indicating increased production of secreted proteins. Indeed, genes involved in canonical Wnt signaling and IGF signaling were upregulated in the IZ and BZ (Fig. S1G), indicating their roles in shaping the injury microenvironment, supported by previous studies showing that these pathways regulate post-injury repair responses, such as cardiomyocyte proliferation ^30–32^ and fibroblast remodeling^33, 34^. As expected, due to infiltration of immune cells, the IZ predominantly increased the expression of immune response-related pathways, including both innate immune response and T cell activation (Fig. S1G). In contrast, the BZ preferentially enhanced focal adhesion and cell migration pathways (Fig. S1G), indicating dynamic cytoskeletal and cell-matrix remodeling, consistent with recent findings that BZ cardiomyocytes undergo mechanical destabilization after MI^29^. Together, these results define transcriptionally distinct spatial zones in neonatal hearts after MI, enabling us to next compare region-specific responses between regenerative and non-regenerative hearts.

The observation that niche composition in P1 hearts, but not P8 hearts, returns to a sham-like state by day 7 post-MI suggests that regenerative and non-regenerative hearts follow divergent repair trajectories after injury. Supporting this observation, Principal Component Analysis (PCA) of the pseudo-bulk transcriptomes showed that the RZ of P1 hearts became increasingly more transcriptionally similar to uninjured sham controls following injury compared to the RZ of P8 hearts (Fig. 1F). Further, the BZ of P1 hearts were clustered more closely with the RZ of P8 hearts than the BZ of P8 hearts (Fig. 1F), indicating that even the injury-adjacent regions exhibit a more advanced recovery state in P1 hearts than P8 hearts. The inverse can also be seen in the BZ of P8 hearts, which had higher transcriptomic overlap with the IZ of both P1 and P8 hearts than the BZ of P1 hearts, indicating a more injured state (Fig. 1F).

To further understand the differential repair trajectories between P1 and P8 spatial regions, we performed a pseudotime analysis across spatial niches starting from sham conditions. This analysis revealed a trajectory progressing from RZ to BZ to IZ, corresponding to the degree of injury (Figs. 1G, S1H). Mapping P1 and P8 spatial regions along this injury trajectory revealed a higher proportion of P1 niches at less injured states (pseudotime < 10) compared to P8 niches (Fig. 1H, I). The BZ and IZ of both P1 and P8 hearts shared similar distributions along the pseudotime trajectory 3 days post-MI (Fig. 1H), indicating a comparable degree of injury. However, by day 7 post-MI, both the BZ and IZ of P1 hearts exhibited a secondary peak shifted towards an earlier pseudotime stage (BZ-E and IZ-E in Fig. J), reflecting a transcriptional redirection towards recovery. This gradient of recovery can also be seen spatially, wherein the earlier pseudotime peaks for the IZ niches (IZ-E) are localized closer to the BZ as compared to the late pseudotime stages (IZ-L) (Fig. 1J). Similarly, the early pseudotime BZ peak (BZ-E) is adjacent to the RZ, whereas the late pseudotime BZ (BZ-L) is located next to the IZ (Fig. 1J). Thus, these spatial patterns indicate that injury recovery is correlated with distance from the injury site, with regeneration initiating in distal regions and progressively expanding toward the site of damage.

To assess whether the differential injury states of P1 and P8 spatial regions reflect differences in cellular composition, we deconvoluted each spatial spot using previous single-cell reference data from matched neonatal conditions^26, 27^ (Methods, Fig. S1I). Cell type prediction across molecular niches revealed niche-specific enrichment of endocardial cells, red blood cells, and mural cells in niches 7, 9, and 12, respectively, consistent with anatomical location (Fig. 1K). IZ regions were dominated by fibroblasts and immune cells, consistent with inflammation and fibroblast activation (Fig. 1K). In contrast, RZ and sham niches were enriched for cardiomyocytes and endothelial cells, whereas the BZ showed increased fibroblasts (Fig. 1K). Correlation analysis of the cellular composition of P1 and P8 spatial regions revealed a high similarity within each anatomical zone (Fig. S1J), indicating that the transcriptomic differences between the P1 and P8 zones are largely driven by distinct gene regulatory programs rather than differences in cellular makeup. Further, as was seen in our pseudotime analysis, the cellular composition of the P1 IZ at day 7 post-MI clustered more closely with the BZ than with the day 3 post-MI P1 IZ (Fig. S1J), suggesting a cellular shift during regeneration that reflects progressive resolution of injury. Taken together, these results show that, following injury, P1 regenerative and P8 non-regenerative hearts comprise transcriptionally distinct regions that diverge into different repair trajectories, supporting regeneration and pathogenic remodeling, respectively.

### Border zone response following injury diverges between regenerative and non-regenerative hearts

The BZ region of injured hearts represents a critical interface between ischemic tissue and the surviving myocardium (Fig. 2A). Previous studies have shown that the adult BZ is a critical site of complex cellular dynamics and tissue remodeling^29^. However, how the BZ of regenerative hearts responds to injury and contributes to regeneration is not well understood. To study that, we sought to identify the early BZ responses that may prime the distinct reparative outcomes in regenerative and nonregenerative hearts. By comparing the BZ transcriptome in P1 and P8 hearts at day 3 post-MI to their corresponding RZ, we identified a shared set of genes upregulated in both P1 and P8 BZ, including canonical BZ markers such as *Nppa*, *Nppb*, *Xirp2*, and *Clu* (Fig. S2A, Table S2). Genes uniquely upregulated in the P1 BZ included key glycolytic enzymes (*Aldoa*, *Tpi1*, *Gapdh*) and ribosomal protein subunits (*Rps*, *Rpl*) (Fig. S2A, Table S2). Analysis of these genes across P1 and P8 spatial regions revealed that the glycolytic pathway was specifically upregulated in the P1 BZ at day 3 post-MI and downregulated in the P8 BZ relative to the RZ regions (Fig. 2B), supporting that glycolysis plays a unique role in heart regeneration^35, 36^. Genes involved in ribosomal biogenesis showed age-dependent downregulation from P1 to P8 regardless of condition or spatial region; however their expression was highest in the P1 BZ at day 3 post-MI (Fig. 2B), suggesting enhanced protein synthesis as part of the early regenerative BZ response. In contrast, genes uniquely upregulated in the P8 BZ were strongly enriched for inflammatory, apoptotic, and ECM pathways (Figs. S2A, 2C, Table S2). Notably, these same pathways were also upregulated in the P8 RZ compared to sham tissue (Fig. 2C), indicating a broad, tissue-wide maladaptive response.

**Figure 2.**
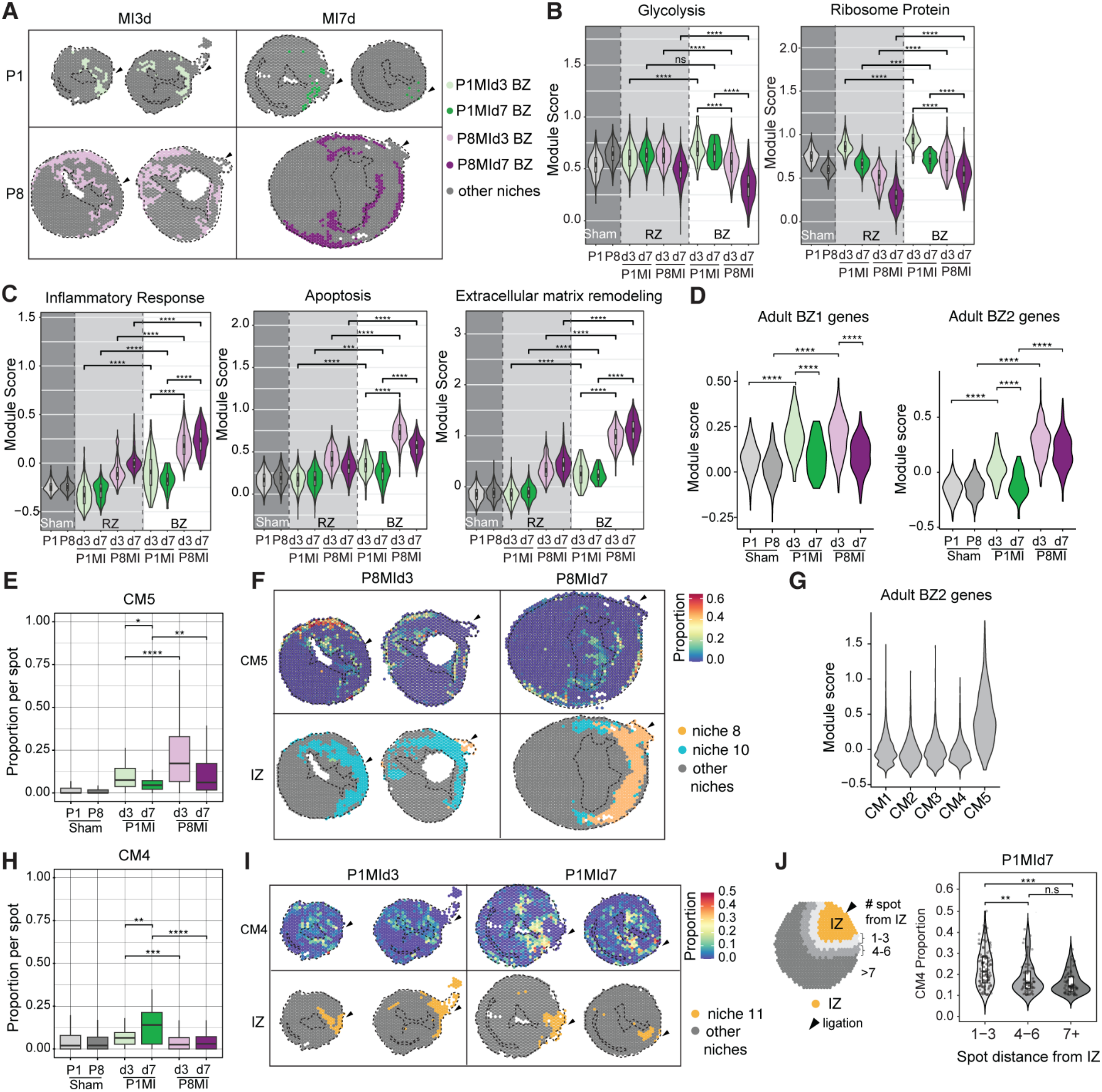
Border zone (BZ) response in neonatal regenerative and nonregenerative hearts. A. Spatial distribution of BZ niches in P1 and P8 hearts at day (d) 3 and d7 post-MI. B. Aggregated expression shown as module scores of genes involved in glycolysis and ribosome biogenesis in P1 and P8 RZ and BZ at d3 and d7 post MI along with corresponding sham niches. ∗∗∗∗p < 0.0001 by Wilcox Rank Sum test. n.s not significant. C. Aggregated expression shown as module scores of genes involved in inflammatory response, apoptosis, and extracellular matrix remodeling in P1 and P8 RZ and BZ at d3 and d7 post MI along with corresponding sham niches. ∗∗∗∗p < 0.0001 by Wilcox Rank Sum test. N.s not significant. D. Aggregated expression shown as module scores of marker genes of adult BZ1 and adult BZ2 (identified in ^29^) in P1 and P8 BZ at d3 and d7 post MI as well as corresponding sham niches. ∗∗∗∗p < 0.0001 by Wilcox Rank Sum test. n.s not significant. E. Cell type deconvolution showing proportion of predicted CM5 cells in P1 and P8 BZ at d3 and d7 post MI as well as corresponding sham niches. ∗p < 0.05, ∗∗p < 0.01, ∗∗∗∗p < 0.0001 by Wilcox Rank Sum test. n.s not significant. F. Spatial distribution of CM5 cell (top) and IZ niches (8 and 10) in P8 hearts at d3 and d7 post-MI. G. Expression shown as module scores of adult BZ2 markers (identified in ^29^) in five neonatal cardiomyocyte populations (CM1-CM5). H. Cell type deconvolution showing proportion of predicted CM4 cells in P1 and P8 BZ at d3 and d7 post MI as well as corresponding sham niches. ∗p < 0.05, ∗∗∗p < 0.001, ∗∗∗∗p < 0.0001 by Wilcox Rank Sum test. n.s not significant. I. Spatial distribution of CM4 cell (top) and the IZ niche (11) in P1 hearts at d3 and d7 post-MI. J. CM4 proportion by cell type deconvolution in spatial spots of P1 hearts at d7 post-MI, grouped by the number of spatial spots (1-3, 4-6, >7) away from the closest IZ niche. ∗∗p < 0.01, ∗∗∗p < 0.001 by Wilcox Rank Sum test. n.s not significant.

Given that our study focuses on neonatal mice, we next sought to determine how the BZ of P1 and P8 hearts compares to that of adult hearts. In adult hearts, the BZ comprises two distinct subdomains: a multicellular layer of structurally intact cardiomyocytes adjacent to the RZ, referred to as BZ1, and a thin layer of morphologically disrupted cardiomyocytes immediately bordering the IZ, referred to as BZ2^29^. We found that both P1 and P8 BZs activated adult BZ1 marker genes (e.g. *Ankrd1*, *Shroom3*, and *Clu*) at day 3 post-MI, but not day 7 (Fig. 2D), indicating a transient adult BZ1-like response shared between regenerative and non-regenerative hearts. In contrast, the P8 BZ showed sustained activation of adult BZ2 markers (e.g., *Xirp2*, *Flnc*, *Cd44*) at days 3 and 7 post-MI, whereas this response resolves by day 7 in P1 BZ (Fig. 2D).

We next investigated how cardiomyocyte-intrinsic programs contribute to the distinct BZ responses observed in P1 and P8 hearts. To this end, we analyzed the composition of five previously defined neonatal CM subtypes using cell-type deconvolution^26^. We found that CM5, an MI-induced population previously shown to be enriched in P8 hearts and associated with pathological remodeling^26^, is present at higher abundance in the P8 BZ compared to the P1 BZ at both days 3 and 7 post-MI (Figs. 2E, 2F, S2B). Notably, CM5 cells exhibit the highest expression of adult BZ2 marker genes (Fig. 2G), indicating that they represent a shared BZ cardiomyocyte state associated with pathological remodeling. In contrast, the P1 BZ, particularly at day 7 post-MI, was enriched for CM4 cells (Fig. 2H, 2I), a cardiomyocyte population previously shown to be associated with regenerative responses following MI^26, 37^. Analysis of CM4 abundance per spatial spot revealed that CM4 frequency becomes increasingly more correlated with proximity to the injury site from day 3 to day 7 post-MI in P1 hearts (Fig. S2C), indicating progressive enrichment of CM4 cells toward the BZ. Indeed, at day 7 post-MI, CM4 cells were most enriched within three spatial spots (∼255 μm) from the IZ border (Fig. 2J). This region includes the secondary BZ subdomain (BZ-E) that maps to earlier stages of injury pseudotime (Fig. S2D), as well as the adjacent RZ. Together, these results reveal distinct transcriptomic and cardiomyocyte phenotypic differences in the BZ of regenerative versus non-regenerative hearts. Specifically, the regenerative BZ response is characterized by rapid resolution of the pathological BZ program observed in P8 and adult hearts, accompanied by induction of CM4 regenerative cardiomyocytes. These findings highlight the BZ as a critical locus for dissecting the mechanisms that drive divergent repair responses following injury.

### SCREEM-seq identifies regenerative signaling pathways in the neonatal injury microenvironment

To identify cell–cell signaling within the injury microenvironment that contributes to the distinct BZ responses in regenerative versus non-regenerative hearts, we first analyzed putative ligand–receptor interactions among spatial niches at day 3 post-MI using CellChat^38^. This analysis identified signaling within and between the BZ and IZ as among the most frequent interaction networks (Fig. S3A). We identified 38 signaling pathways uniquely upregulated in the IZ and BZ of P1 hearts, 12 in P8 hearts, and 63 shared between P1 and P8 hearts (Fig. 3A). Focusing on P1-enriched interactions, we further filtered these pathways based on their MI-dependent ligand upregulation (Fig. S3B), receptor expression in cardiac cells (Fig. S3C), and implicated role in tissue repair. This narrowed our list down to 13 pathways, including Bmp2, Ccl24, Gas6, Gdf10, Igf2, Igfbp3, Lgals9, Mdk, Osm, Pros1, Ptn, Slit2, and Wnt4 (Fig. 3B). Analysis of our neonatal heart scRNAseq dataset showed that these ligands are produced by in diverse cardiac cell populations, including endothelial cells (*Lgasl9*), endocardial cells (*Igf2* and *Lgasl9*), epicardial cells (*Gas6*, *Wnt4*, and *Slit2*), fibroblasts (*Gdf10*, *Mdk*, *Pros1*, *Ptn*, and *Slit2*), mural cells (*Bmp2*), and immune cells (Bmp2, *Ccl24*, Gas6, Lgasl9, and *Osm*) (Fig. S3C).

**Figure 3.**
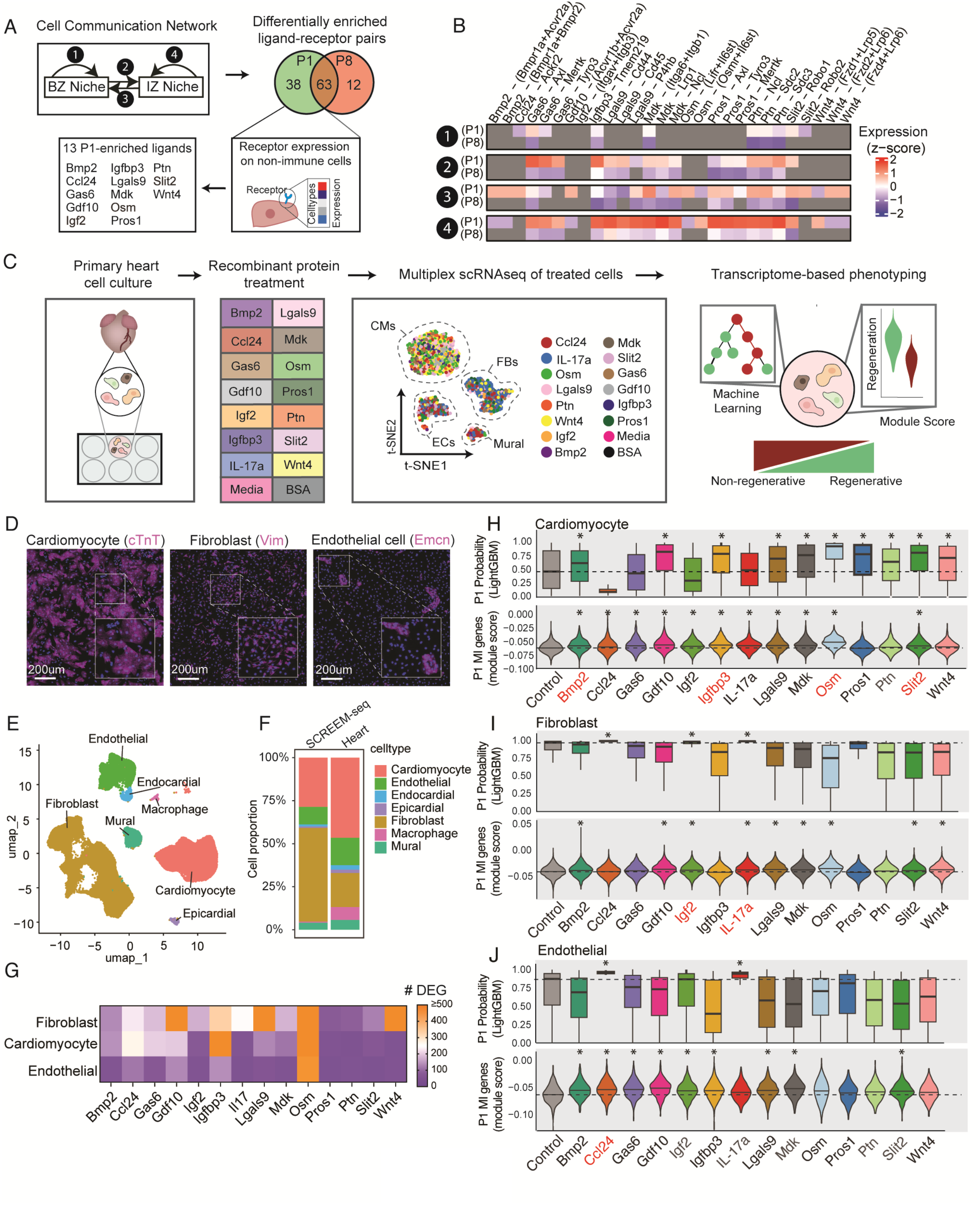
SCREEM-seq identifies transcriptional responses to regeneration microenvironmental signals in individual cardiac cell types. A. Schematics illustrate the identification of 13 P1-enriched signaling ligands from the signaling communications within BZ (1), from BZ to IZ (2), from IZ to BZ (3), and within IZ (4). B. Specific ligand-receptor pairs identified by CellChat analysis to be enriched in P1 hearts, grouped by their predicted interaction directionality from A. C. Schematics showing the workflow of SCREEM-seq. D. Immunostaining of endothelial cells (marked by Endomucin), fibroblasts (marked by Vimentin) and cardiomyocytes (marked by cTnT) from co-cultured cells in SCREEM-seq. Scale bar, 200μm. E. UMAP showing identified cell types from SCREEM-seq. Cells from all 16 samples are shown. CM: cardiomyocytes, FB: fibroblasts, EC: endothelial cells, Endo: endocardial cells, Epi: epicardial cells. F. Proportion of cell types identified in E from SCREEM-seq and from previously published scRNAseq data of native neonatal hearts ^26, 27^. G. Heatmap showing the number of differentially expressed genes (DEG) by each of the 14 protein ligand treatments in cardiomyocytes, fibroblasts, and endothelial cells, compared to BSA and untreated controls. H-J. Top: Probability for a P1-like transcriptome state predicted by LightGBM machine learning in each ligand protein treated and control (BSA + untreated) conditions. Bottom: Aggregated expression of MI-upregulated genes specifically in P1 cells compared to P8 cells in each ligand protein treated and control (BSA + untreated) conditions. Analysis in cardiomyocytes (H), fibroblasts (I) and endothelial cells (J). Box plots are shown as medium ± quartiles. ∗p < 1E-5 by Wilcox Rank Sum test. Ligands showing significant p-values from both LightGBM and module score analyses are highlighted in red.

Because immune cells are heterogeneous and were underrepresented in our whole-heart scRNA-seq dataset (Fig. S1I), we next analyzed published immune cell-enriched scRNA-seq data from neonatal regenerating hearts containing multiple myeloid and lymphoid lineages to more precisely define the immune sources of these ligands (Fig. S3D, E). This analysis identified the specific immune cell sources expressing *Bmp2*, *Ccl24*, *Gas6*, *Lgals9*, and *Osm* (Fig. S3F). We recently identified a unique T cell population expressing the immunosuppressive molecule PD-1 that represents the predominant T cell subset infiltrating the neonatal regenerating heart after injury^14^, suggesting a regulatory role for these neonatal T cells during heart regeneration. Notably, *Il17a*, a cytokine implicated in skin wound healing^39^, was among the most highly enriched genes in this PD-1+ T cell population (Fig. S3E). We therefore hypothesized that IL-17a may function as a regeneration-promoting T-cell signal and included IL-17a among our regeneration-enriched ligands, resulting in 14 total ligands for downstream functional studies.

Receptor analysis for these P1-enriched ligands showed broad expression across multiple cardiac cell types (Fig. S3C), suggesting they play pleiotropic functions in the cardiac microenvironment. To systematically study their functions across different cardiac cell populations, we developed a method called Single-Cell REgenerative Environmental Mapping by sequencing (SCREEM-seq) (Fig. 3C). In SCREEM-seq, we established a multicellular primary cardiac culture system derived from neonatal hearts. This platform enabled us to treat diverse cardiac cells with individual recombinant ligand proteins in a physiologically relevant *in vitro* ecosystem and map the transcriptional response across cell types through multiplexed scRNAseq. Immunostaining of isolated primary heart cells confirmed that our culture system effectively retains the major cardiac cell types, such as cardiomyocytes, fibroblasts, and endothelial cells (Fig. 3D). Notably, endothelial cells routinely formed vessel-like structures, indicating that cells within our tissue-derived culture system maintain functional properties and engage in cell-cell interactions characteristic of an *in vivo* cardiac microenvironment.

We profiled the transcriptomic effect following the treatment of each of these 14 P1-enriched ligands (with BSA and untreated controls) in the SCREEM-seq system using the 10x Genomics On-Chip Multiplexing scRNA-seq platform. For each sample, we profiled an average of ∼5,000 cells, capturing approximately 2000 genes per cell (Fig. S4A). Integration across samples revealed seven major cardiac cell types: cardiomyocytes, fibroblasts, endothelial cells, endocardial cells, mural cells, macrophages, and epicardial cells (Fig. 3E). Although fibroblasts were expanded compared with native hearts as expected in a culture system, the relative proportions of the other cell types closely mirrored those observed *in vivo* (Fig. 3F), demonstrating that our culture system can largely recapitulate the diversity of cell populations and their relative proportions of the native heart. Additionally, the relative cell type frequencies remained stable after ligand protein stimulation (Fig. S4B).

To validate that SCREEM-seq captures transcriptional responses to signaling activation, we analyzed differentially expressed genes (DEGs) induced by each recombinant ligand. We focused on cardiomyocytes, fibroblasts, and endothelial cells, which are the most abundant and functionally important cell types in the regeneration process, finding a median of 103 DEGs, with over 40 DEGs detected in at least one of the three cell types (Table S3, Fig. 3G). Some ligands elicited highly cell type-restricted responses (for example, Il17a and Wnt4 predominantly affected fibroblasts), whereas other ligands induced broader transcriptional changes across multiple cardiac cell types (Fig. 3G). Notably, for ligands that act on all three cell types, such as Ccl24, Gdf10, Igfbp3, and Osm, the majority of DEGs were unique to a single cell type (Fig. S4C), suggesting cell type–specific functions within the cardiac tissue.

To delineate the functional impact of each signaling pathway on regenerative phenotypes, we trained a Light Gradient Boosting Machine (LightGBM) classifier^40^ on transcriptomes of cardiomyocytes, fibroblasts, and endothelial cells from P1 and P8 MI hearts using previous scRNAseq datasets^26, 27^ (Fig. S1I; see Methods). Because the transcriptome provides a comprehensive readout of cellular phenotypic state, we applied these classifiers to ligand-treated cells to predict whether each treatment promotes a P1-like regenerative or P8-like non-regenerative cardiac state. To complement this machine learning–based approach, we further assessed the extent to which each recombinant protein treatment elicited P1- or P8-specific injury responses seen in our reference datasets by gene module score analysis (see Methods).

Our analyses showed that many P1-enriched ligands promoted both a P1-like cardiomyocyte transcriptional state (by LightGBM) and a regenerative injury response (by module scores). These include Gdf10, Lgals9, and Mdk, which have not been previously implicated in heart regeneration, as well as known pro-proliferative factors such as Bmp2, Igfbp3, Osm, and Slit2 (Fig. 3H) ^32, 41–43^. Among these, Osm consistently produced the strongest induction of the P1-like cardiomyocyte state (Fig. 3H, top), the regenerative injury response (Fig. 3H, bottom), and the CM4 regenerative gene program (Fig. S4D). Osm, a member of the IL-6 cytokine family, has been shown to promote neonatal heart regeneration by regulating cardiomyocyte dedifferentiation and proliferation^42, 44^. Although it functions as a pleiotropic factor, its effects are highly context dependent^45–48^. Consistent with this, our analysis shows that, despite the robust transcriptional responses in fibroblasts and endothelial cells (Figs. 3G, S4C), Osm did not promote a regenerative transcriptome state in these cell types (Fig. 3I, J).

In fibroblasts, Igf2 and IL-17a treatments significantly increased the likelihood of adopting a P1-like transcriptional state (Fig. 3I, top) and the associated regenerative injury response (Fig. 3I, bottom), suggesting they enable a pro-regenerative fibroblast phenotype. In line with this, IL-17a suppressed the non-regenerative injury response in P8 fibroblasts (Fig. S4E). Although IL-17a is classically recognized as a pro-inflammatory cytokine, it has also been implicated in tissue repair, including retinal neovascularization^49^, nerve regeneration^50^, and skin wound re-epithelialization^39^. However, its role in heart regeneration has not been studied, highlighting a previously unappreciated role for IL-17a in modulating fibroblast response during cardiac regeneration.

Lastly, several P1-enriched ligands promoted a regenerative injury response in endothelial cells (Fig. 3J, bottom). Among these, Ccl24 and IL-17a increased the P1-like endothelial transcriptional state (Fig. 3J, top), with Ccl24 additionally suppressing the P8-associated injury response (Fig. S4F). Together, our use of SCREEM-seq allowed us to systematically profile the transcriptional effects of regeneration-associated signaling pathways in a heterogeneous cardiac tissue culture system. This systematic approach delineated cell type-specific regenerative responses, providing mechanistic insights into coordinated regenerative processes within injured tissue microenvironment.

### Osm, IL-17a, and Ccl24 from the neonatal injury microenvironment promote cell-type specific regenerative phenotypes

We next aimed to validate our SCREEM-seq predictions using orthogonal cell culture-based assays that model regeneration responses. We focused on Osm, IL-17a, and Ccl24, which were identified as top factors driving regenerative responses in cardiomyocytes, fibroblasts, and endothelial cells, respectively. Notably, all three factors are predominantly expressed by immune cells (Fig. S3F). We next compared the expression levels of these factors in neonatal and adult immune populations, reasoning that their enrichment in the regenerating microenvironment reflects higher expression in neonatal immune cells recruited after MI. By integrating scRNA seq data from P1 neonatal and adult hearts at days 1, 3, and 7 after MI^16, 27, 51^, we found that *Osm* is expressed in neonatal neutrophils, macrophages and mast cells, with neutrophil being the most prominent source, whereas in adults it is restricted to neutrophils and macrophages (Fig. 4A, B). While Osm expression in macrophages is comparable between neonates and adults, its expression in neutrophils is markedly reduced in adults. Ccl24 is predominantly expressed in macrophages, with higher levels in neonates than in adults (Fig. 4B). As expected, Il17a is most highly expressed in TCRγδ T cells, which we previously showed to express PD-1^14^, and its expression significantly declines from neonates to adults (Fig. 4B). Consistent with the CellChat analysis, module scores for *Osm*, *Ccl24*, and *Il17a* are highest in the IZ of P1 MI hearts (Fig. 4C). These results highlight that neonatal immune cells recruited to the injured tissue express higher levels of Osm, Ccl24, and IL-17a, acting as a key source of pro-regenerative signals that drive coordinated tissue repair.

**Figure 4.**
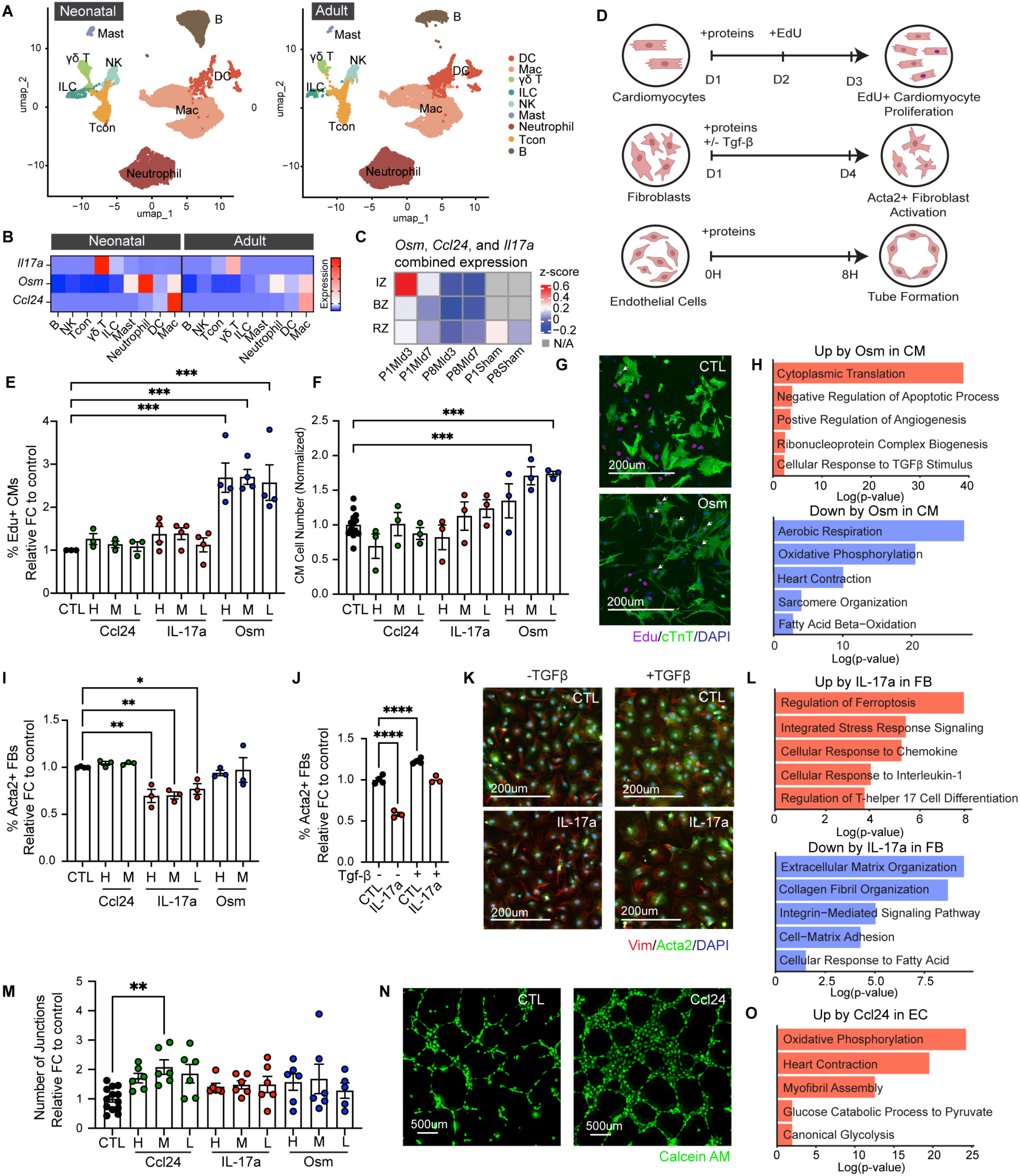
Osm, IL-17a and Ccl24 promote regenerative phenotypes in cardiomyocytes, fibroblasts and endothelial cells, respectively. A. UMAP showing immune cell populations identified from combined neonatal ^16^ and adult ^51^ scRNAseq data. DC: dendritic cells; Mac: macrophage; γδ T: TCRγδ T cell; ILC: innate lymphoid cell; NK: natural killer cell; T con: conventional T cell. B. Expression of *Il17a*, *Osm*, and *Ccl24* in neonatal immune cell population compared to their adult counterparts. C. Aggregated expression of Osm, Ccl24 and Il17a in IZ, BZ, and RZ of P1 and P8 hearts at day (d) 3 and d7 post-MI and corresponding sham niches. Color scale represents z-score of expression. D. Schematics of cell culture assays to assess cardiomyocyte cell cycle activity (by Edu labeling), fibroblast activation (by Acta2 staining) in the presence or absence of Tgf-b, and endothelial cell tube formation. E. Percentage of Edu+ cardiomyocytes in Ccl24-, IL-17a- and Osm-treated cells at high (H), medium (M) and low (L) concentrations normalized to BSA-treated control (CTL). ∗p < 0.05, by one-way ANOVA. Data are represented as mean ± SEM. F. Total cardiomyocyte number in Ccl24, IL-17a and Osm treated cells at high (H), medium (M) and low (L) concentrations normalized to BSA treated control (CTL). ∗p < 0.05, by one-way ANOVA. Data are represented as mean ± SEM. G. Representative images of Edu+ cardiomyocytes (marked by cTnT) in BSA-treated control and Osm (medium concentration) treated groups. Scale bar, 200μm. H. Gene Ontology (GO) pathways enriched for upregulated (red) and downregulated (blue) genes in Osm-treated cardiomyocytes compared to CTL from SCREEM-seq. I. Percentage of myofibroblasts (Acta2+) in Tgf-b treated fibroblasts that are simultaneously treated individually with Ccl24, IL-17a and Osm at high (H), medium (M) and low (L) concentrations. Fold-change (FC) normalized to BSA-treated control (CTL) are shown. ∗p < 0.05, by one-way ANOVA. Data are represented as mean ± SEM. J. Percentage of myofibroblasts (Acta2+) in BSA (CTL) or IL-17a (medium concentration) treated fibroblasts with and without Tgf-b treatment. Fold-change (FC) normalized to BSA treated control (CTL) are shown. ∗p < 0.05, by one-way ANOVA. Data are represented as mean ± SEM. K. Representative images of myofibroblasts (Acta2+ Vim+) in BSA (CTL) or IL17a (medium concentration) treated fibroblasts with and without Tgf-b treatment. Scale bar, 200μm. L. Gene Ontology (GO) pathways enriched for upregulated (red) and downregulated (blue) genes in Il17a-treated fibroblasts compared to BSA controls from SCREEM-seq. M. Number of branching junctions in Ccl24, IL17a and Osm treated human umbilical vein endothelial cells (HUVECs) at high (H), medium (M) and low (L) concentrations normalized to BSA treated control (CTL). ∗p < 0.05, by one-way ANOVA. Data are represented as mean ± SEM. N. Representative images of tube networks formed by HUVECs in BSA (CTL) or Ccl24 (medium concentration) treatment conditions. Cells are visualized with the live-cell dye Calcein AM. Scale bar, 500μm. O. Gene Ontology (GO) pathways enriched for upregulated genes in Ccl24-treated HUVECs compared to BSA controls from SCREEM-seq.

To validate their cell type-specific pro-regenerative functions predicted by SCREEM-seq, we cultured primary neonatal mouse cardiomyocytes, primary cardiac fibroblasts, and human umbilical vein endothelial cells (HUVECs), and treated them with recombinant ligands at low (L), medium (M), and high (H) concentrations (see Methods). We then assessed cardiomyocyte cell cycle activity, fibroblast activation and regression, and endothelial tube formation as functional readouts of key regenerative processes (Fig. 4D). Cardiomyocyte cell cycle activity was assessed by EdU incorporation, which marks cells undergoing DNA synthesis, as well as by changes in total cell number. Among the three factors, Osm robustly increased the percentage of EdU-positive cardiomyocytes and total cell numbers across all tested concentrations (Fig. 4E-G). GO term analysis of Osm-upregulated genes in cardiomyocytes revealed enrichment of pathways related to ribosome biogenesis, negative regulation of apoptosis, and positive regulation of angiogenesis (Fig. 4H). In contrast, genes downregulated by Osm were enriched for oxidative phosphorylation, sarcomere organization, and fatty acid β-oxidation, consistent with a dedifferentiated cardiomyocyte state (Fig. 4H)^42, 44^. Consistent with our SCREEM-seq predictions, IL-17a and Ccl24 had minimal effects on cardiomyocyte cell cycle activity (Figs. 4E, 4F, S5C).

Next, we assessed fibroblast activation following TGFβ-induced myofibroblast differentiation, reasoning that factors that reduce Acta2⁺ myofibroblast formation may attenuate fibroblast activation and promote scar resolution during neonatal heart regeneration. Among the three ligands, IL-17a was predicted by SCREEM-seq to promote a pro-regenerative fibroblast phenotype. Consistent with this prediction, IL-17a, but not Osm or Ccl24, suppressed TGFβ-induced Acta2⁺ myofibroblast differentiation across all concentrations (Fig. 4I, S5D). IL-17a also attenuated spontaneous fibroblast activation in the absence of TGFβ (Fig. 4J, K). GO term analysis showed that IL-17a-treated fibroblasts upregulated genes associated with interleukin-1 signaling and Th17 cell regulation, consistent with its known function (Fig. 4L). Genes downregulated by IL-17a were associated with extracellular matrix organization and integrin-mediated signaling pathways (Fig. 4L). RT–qPCR further confirmed that key fibrosis-associated genes, including *Postn*, *Acta2*, *Col6a1*, *Col14a1*, and *Col11a1*, were significantly reduced following Il17a treatment (Fig. S5E).

Finally, we used a tube formation assay to model angiogenesis, a necessary process to revascularize damaged tissue during heart regeneration. Ccl24 at the medium concentration significantly enhanced endothelial network formation, shown by increased numbers of closed loops as well as junctions at tube branching points compared to controls (Figs. 4M, 4N, S5F). GO term analysis showed that Ccl24-treated endothelial cells upregulated genes involved in oxidative phosphorylation and glucose metabolism, suggesting a metabolic mechanism underlying its pro-angiogenic effects (Fig. 4O). Consistent with the SCREEM-seq predictions, neither IL-17a nor Osm significantly promoted endothelial tube formation (Figs. 4M, S5G).

Together, these functional assays validate our SCREEM-seq predictions and identify Osm, IL-17a, and Ccl24 as pro-regenerative factors acting on cardiomyocytes, fibroblasts, and endothelial cells, respectively. Notably, these cell type-specific pro-regenerative effects could not be predicted solely based on receptor expression levels or the magnitude of transcriptomic changes in each cell type (Fig. S5H), underscoring the importance of functionally mapping transcriptional responses to phenotypic outcomes, which is uniquely enabled by our SCREEM seq approach.

### Combined Osm, IL-17a, and Ccl24 treatment improves heart repair

Having established the cell-type specific pro-regenerative response of Osm, IL-17a and Ccl24, we next asked if these effects could be cumulative as an effective therapeutic strategy. To this end, we first tested whether combining Osm, IL-17a, and Ccl24 (abbreviated for OLC) could effectively promote regenerative phenotypes in cardiomyocytes, fibroblasts, and endothelial cells. Combined OLC treatment significantly increased EdU-positive cardiomyocytes and total cell number across all concentrations (Figs. 5A, S5I). It also reduced the number of Acta2⁺ myofibroblasts both in the presence and absence of TGFβ (Fig. 5B). In addition, combined OLC treatment enhanced endothelial tube formation, as indicated by increased loop structure numbers (Fig. 5C). Notably, this effect was most pronounced at the medium concentration, suggesting dose-dependent optimization of regenerative responses.

**Figure 5.**
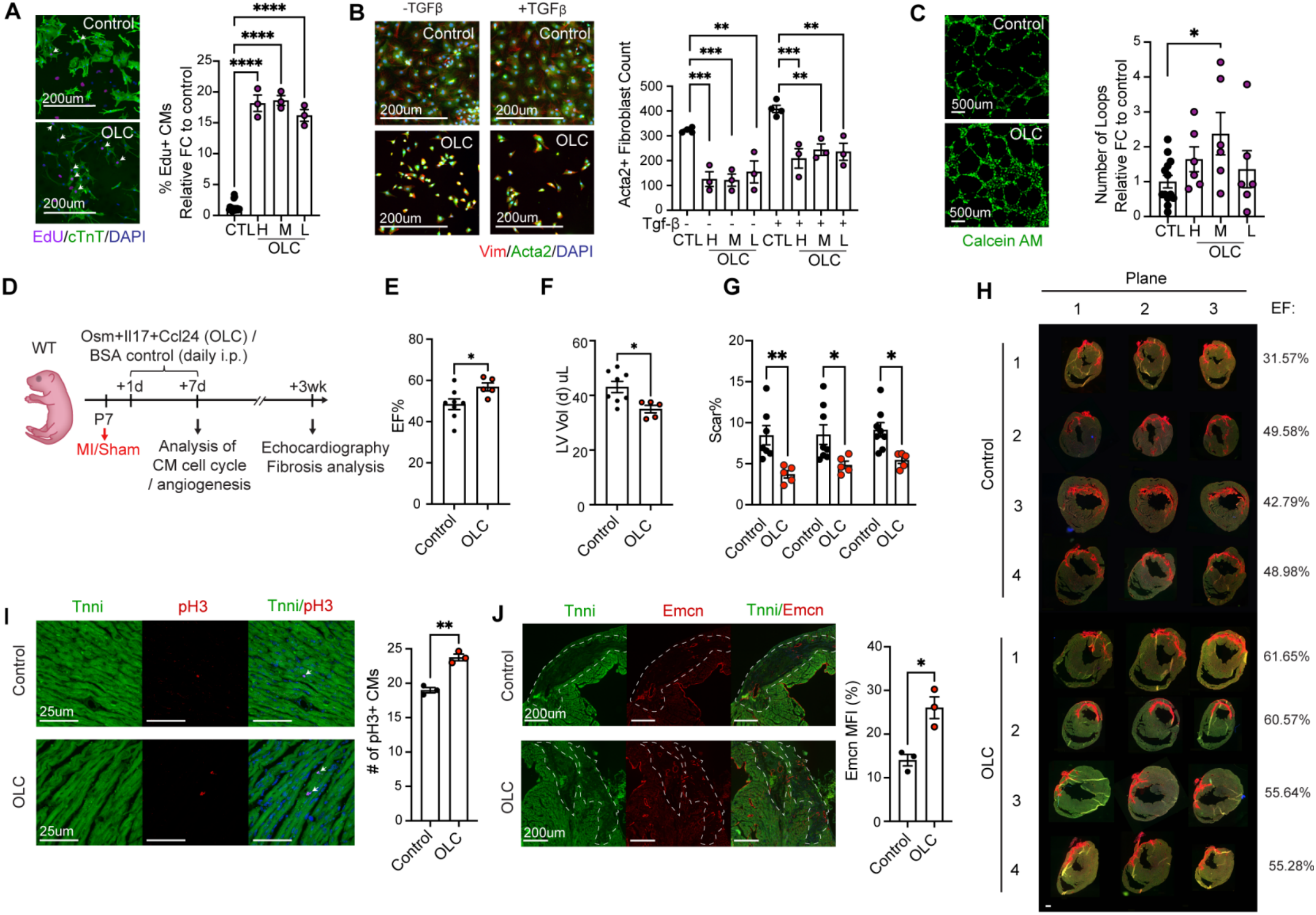
Combined Osm, IL-17a, and Ccl24 treatment improves heart repair. A. Left: Images of Edu+ cardiomyocytes (marked by cTnT) in BSA-treated control (CTL) and combined Osm, IL-17a, and Ccl24 (OLC, medium concentration) treated groups. Right: Quantification of the percentage of Edu+ cardiomyocytes in OLC-treated groups at high (H), medium (M) and low (L) concentrations normalized to CTL control. ∗p < 0.05, by one-way ANOVA. Data are represented as mean ± SEM. Scale bar, 200μm. B. Left: Images of myofibroblasts (Acta2+ Vim+) in CTL or OLC treated fibroblasts with and without Tgf-b treatment. Right: Percentage of myofibroblasts (Acta2+) in CTL or OLC-treated groups at high (H), medium (M) and low (L) concentrations normalized to CTL control. ∗p < 0.05, by one-way ANOVA. Data are represented as mean ± SEM. Scale bar, 200μm. C. Left: Representative images of tube networks formed by HUVECs in CTL- or OLC-treated (medium concentration) groups. Cells are visualized by the live-cell dye Calcein AM. Right: Number of loops in OLC-treated HUVECs at high (H), medium (M) and low (L) concentrations normalized to CTL control. ∗p < 0.05, by one-way ANOVA. Data are represented as mean ± SEM. Scale bar, 500μm. D. Schematics showing experimental design for recombinant ligand protein injection and timepoints of sample collections. E. Ejection fraction (EF) of mice injected with BSA control or combined OLC proteins at 3 weeks after MI at P7 (n = 8 for CTL, n = 5 for OLC). ∗p < 0.05, by two tailed, student’s t test. Data are represented as mean ± SEM. F. Left ventricular diastolic volume (LV Vol (d)) of mice injected with BSA control or combined OLC proteins at 3 weeks after MI at P7 (n = 8 for CTL, n = 5 for OLC). ∗p < 0.05, by two tailed, student’s t test. Data are represented as mean ± SEM. G. Percentage of scar area (measured by WGA) normalized by heart section size in mice injected with BSA control or combined OLC proteins at 3 weeks after MI at P7 (n = 8 for CTL, n = 5 for OLC). Quantifications at 200, 400, and 600 μm below the suture are shown. ∗p < 0.05, by two tailed, student’s t test. Data are represented as mean ± SEM. H. WGA staining of transverse sections of hearts of mice injected with BSA control or combined OLC proteins. Samples were collected at 3 weeks after MI at P7. Images of heart sections at 200, 400, 600, and 800 μm below the ligation point are depicted. Four representative hearts are shown for each group, and their ejection fraction (EF) measurements are noted. Scale bar, 500 μm. I. Immunostaining of cTnT (green) and pH3 (red) on transverse sections from hearts of mice injected with BSA control or combined OLC proteins (left) at 7 days after MI at P7. Number of pH3^+^ and cTnT^+^ cells per heart cross section in CTL or OLC-treated hearts (n = 3 hearts for each group, each heart is averaged among 3 sections). ∗∗p < 0.01, by two tailed, student’s t test. Data are represented as mean ± SD. Scale bar, 25 μm. J. Immunostaining of cTnT (green) and Emcn (red) on transverse sections from hearts of mice injected with BSA control or combined OLC proteins (left) at 7 days after MI at P7. Emcn integrated signal intensity normalized by the area of injury and border tissue (identified by lack of cTnT staining and marked by dashed white lines) in CTL or OLC-treated hearts (n = 3 hearts for each group, each heart is averaged among 3 sections). ∗p < 0.05, by two tailed, student’s t test. Data are represented as mean ± SD. Scale bar, 200 μm.

Finally, we tested whether combined OLC treatment could improve *in vivo* heart repair after MI. To this end, we combinatorially delivered recombinant Osm, IL-17a, and Ccl24 proteins to P7 non-regenerative mice after MI *via* intraperitoneal injection (Fig. 5D). Proteins were administered within 12 hours after MI and continued daily for 7 days. Echocardiography and WGA staining were performed at 3 weeks post-MI to measure heart function and fibrosis area (Fig. 5D). We observed significantly improved cardiac function in mice that received OLC combined protein treatment compared to BSA-treated controls, shown as increased ejection fraction (Fig. 5E), increased fractional shortening (Fig. S5J), and reduced end-diastolic and end-systolic volumes (Figs. 5F, S5 K). Importantly, OLC-treated mice also showed reduced scar area (Fig. 5G, H), consistent with its role in inhibiting fibroblast activation.

To further assess whether OLC treatment enhances angiogenesis and cardiomyocyte cell cycle activity, we performed immunohistochemical analysis at day 7 post-MI. The proportion of cardiomyocytes expressing pH3, a marker of G2/M cell cycle progression, was significantly increased in combined ligand-treated mice (Fig. 5I), indicating enhanced cardiomyocyte cycling.

We also observed increased vascular coverage, marked by Emcn, in the IZ and BZ of treated hearts (Fig. 5J), indicating enhanced angiogenesis. Together, these results demonstrate that *in vivo* combined delivery of Osm, IL-17a, and Ccl24 reduces scarring and promotes cardiomyocyte cell cycle activity and vascular network formation, ultimately improving cardiac function in otherwise non-regenerative hearts.

## Discussion

Microenvironmental signals within the injury milieu provide instructive cues that shape cellular responses following injury. Previous studies have largely focused on the effects of individual pathways in specific cell types, which, although provided important mechanistic insights, do not adequately address how signaling networks act collectively within a spatially heterogeneous tissue to generate functional regenerative outcomes. Here, by integrating spatial transcriptomics with a transcriptome-based phenotypic screening strategy, we systematically identified signaling pathways enriched in the neonatal regenerating microenvironment and their functions in coordinating cell type-specific responses during heart regeneration. This was enabled by the SCREEM-seq framework we established, which studied transcriptional responses to 14 regeneration-associated signaling ligands using a tissue-derived, multi-lineage cardiac cell culture system. By single-cell RNA sequencing and machine learning-based phenotypic prediction, we quantitatively link these signals to regenerative transcriptional states, followed by functional validation both *in vitro* and *in vivo*. Our study identified immune-derived ligands— Osm, IL-17a, and Ccl24, as the most prominent signals that selectively promote regenerative programs in cardiomyocytes, fibroblasts, and endothelial cells, respectively. Importantly, combined delivery of these factors enhances cardiac repair in non-regenerative hearts *in vivo*. Our findings support a model in which the local signaling landscape coordinates multi-lineage regeneration and highlight the therapeutic potential of combinatorially targeting these signals to modulate multiple cell types to enhance functional tissue repair.

A key insight from this study is that regenerative signaling is inherently cell type-specific. This specificity manifests in two ways. First, certain ligands, such as IL-17a and Wnt4, primarily affected the transcriptome of a single cell type, despite receptor expression in multiple cell types (as observed for Wnt4). Second, although many ligands, such as Ccl24, Gdf10, Igfbp3, and Osm, influenced the transcriptomes of multiple cell types, their effects remained highly cell type-specific. Mechanisms that govern this functional specificity may involve differential utilization of cell type-specific receptors that elicit distinct intracellular signaling responses, cell state-dependent responses to pathway activation, and secondary effects in other cell types that mediate additional intercellular interactions. This highlights an important principle that shared signaling inputs can generate diverse functional outputs depending on cellular context, which may be a feature essential for coordinated tissue repair, providing a convenient avenue for potential therapeutics to target multiple regeneration processes.

A central finding of this study is the identification of immune-derived ligands—Osm, IL-17a, and Ccl24—as key drivers of cell type-specific regenerative responses. These factors collectively promote cardiomyocyte cell cycle activity, suppress fibroblast activation, and enhance angiogenesis. All three factors are expressed at higher levels in neonatal immune populations compared to their non-regenerative, adult counterparts, demonstrating the unique function of the neonatal immune system in orchestrating the regenerative signaling network and promoting tissue healing. Consistent with this, several studies have shown that neonatal immune cell populations, including macrophages^13, 16^, regulatory T cells^15, 52^, and B cells^53^, play essential roles in modulating regenerative responses in the heart. In line with this, we recently showed that neonatal T cells exhibit elevated activity of the immunosuppressive PD-1/PD-L1 pathway, required for neonatal heart regeneration^14^. These findings demonstrate that the neonatal immune system functions not merely as a responder to injury, but as instructive signals that coordinate tissue repair. Harnessing such pro-regenerative immune programs may therefore represent a promising strategy for therapeutic tissue repair.

SCREEM-seq provides mechanistic insight into how these ligands reprogram cellular states. We show that Osm-treated cardiomyocytes upregulate cytoplasmic translation and ribonucleoprotein complex biogenesis, likely reflecting increased anabolic activity to support cardiomyocyte proliferation. At the same time, these cells downregulate oxidative phosphorylation and fatty acid β-oxidation—metabolic pathways known to inhibit cardiomyocyte regeneration^54, 55^. This supports a dedifferentiated cardiomyocyte phenotype, consistent with Osm’s reported role in activating YAP signaling^42^, which is known to promote cardiomyocyte dedifferentiation^56^ and metabolic reprogramming^57^. In a lung infection model, Osm was shown to promote alveolar epithelial cell proliferation by suppressing type I interferon (IFN-I) signaling^35^.

In adult ischemic hearts, IFN-I responses are induced in BZ cardiomyocytes and contribute to pathological remodeling^58^. These observations raise the possibility that exogenous Osm administration may suppress IFN-I signaling in BZ cardiomyocytes, thereby additionally promoting an immunosuppressive environment that could further improve cardiac repair.

Our findings propose an anti-fibrotic function of IL-17a, supported by reduced myofibroblast differentiation following Tgf-β treatment and downregulated ECM gene expression in IL-17a treated cardiac fibroblasts. The destabilizing effects of IL-17 on the collagen matrix have been reported in other systems, including diabetic chronic skin wounds^59^ and pulmonary tuberculosis^60^, through activation of matrix metalloproteinases that degrade collagen and other ECM components. Although IL-17a is best known as a pro-inflammatory cytokine in the context of Th17 T cells^61^, our findings identify its previously unrecognized role in cardiac fibroblast state transition and suggest that this context-dependent function may be harnessed to limit pathological fibrosis.

Ccl24 appears to act through noncanonical signaling mechanisms to promote angiogenesis, as its typical receptor, *Ccr3*, was detected only in immune cells in our scRNA-seq data. One candidate receptor is *Ackr2*, an atypical chemokine receptor with broad ligand-binding capacity^62^, including Ccl24, expressed in endothelial cells. Whether Ackr2 mediates Ccl24’s function in endothelial cells warrants further studies. Previous studies have reported Ccl24’s role in promoting cardiomyocyte proliferation^15, 63^. While our SCREEM seq showed that Ccl24 treatment upregulated the regenerative cardiomyocyte injury response, its effect was less potent compared to Osm. Additionally, although not identified in our study, Ccl24 has been reported to activate cardiac fibroblasts and contribute to pathological remodeling in adult heart disease^64, 65^, indicating that its function is highly context dependent.

Our spatial transcriptomic analyses enabled precise delineation of IZ, BZ, and RZ regions in ischemic hearts, which are otherwise difficult to resolve by microdissection. We found that, already by day 7 post-MI, regenerative hearts exhibited a trajectory toward recovery across all three regions. This highlights that early responses within the first week after injury are critical in determining reparative outcomes and therefore may represent the best therapeutic window.

While our study focuses on signaling interactions between the IZ and BZ, CellChat analysis also predicted robust communication across other regions, particularly between the endocardium and both the IZ and BZ. These findings support a regulatory role for the endocardium in heart regeneration^13, 32^ and identified candidate signaling pathways for future investigation. In addition, we identified putative signaling interactions between the IZ and RZ, suggesting that local injury can broadly influence distal, healthy tissue through long-range signaling mechanisms. This is consistent with the substantial transcriptomic remodeling we observed in the RZ following injury. Future studies leveraging SCREEM-seq could further dissect how these long-range signals contribute to tissue-wide coordination of repair.

In summary, our work establishes a conceptual framework in which tissue regeneration is driven by coordinated, cell type-specific responses to a dynamic signaling environment. By functionally decoding these signals, SCREEM-seq provides a generalizable strategy to identify and manipulate regenerative pathways. These findings not only advance our understanding of how complex tissues regenerate but also offer a blueprint for therapeutically reprogramming non-regenerative organs through targeted modulation of microenvironmental signaling networks.

### Limitation

Our SCREEM-seq relies on neonatal cardiac cells, which differ from adult cells in their baseline states and responsiveness to signals. In addition, immune cells are underrepresented in our culture system, limiting our ability to capture immune-mediated interactions. Finally, systemic protein delivery lacks spatial precision. Future work incorporating adult-derived cells, immune components, and localized delivery strategies will further refine the translational potential of this approach.

## Methods

### Mice

All mouse experiments complied with all relevant ethical regulations and were performed according to protocols approved by the Institutional Animal Care and Use Committees at Boston Children’s Hospital IACUC regulations. All mice used in this study were housed at the pathogen-free Animal Resource Center and were bred inside an SPF facility with 12 h light/dark cycles with a temperature of 18–24 °C and humidity of 35–60% and monitored daily with no health problems. All animals were housed in groups of a maximum five per cage with ad libitum access to food and water.

### Neonatal MI

Timed-pregnant wildtype C57BL/6 mice were used to deliver pups for neonatal MI surgery at P1 or P7/P8. Neonatal mice were anesthetized by hypothermia, and neonatal MI was performed as described previously^66^. Briefly, neonatal mice were anesthetized by hypothermia on an ice bed. Lateral thoracotomy at the fourth intercostal space was performed by blunt dissection of the intercostal muscles after skin incision. A tapered needle attached to a non-absorbable 8-0 suture (PROLENE, Ethicon) was passed through the mid-ventricle below the origin of the LAD coronary artery and tied to induce infarction. The pericardial membrane remained intact after LAD ligation. Myocardial ischemia is indicated by the light pallor of the myocardium below the ligature after suturing. After LAD ligation, neonates were removed from the ice, thoracic wall incisions were sutured with a 7-0 non-absorbable suture, and the skin wound closed by using skin adhesive. Sham-operated mice underwent the same procedure involving thoracotomy without LAD ligation.

### Spatial transcriptome library preparation

The spatial transcriptome analysis on heart sections was performed using the Visium Spatial Gene Expression Reagents Kits (10×Genomics) according to the manufacturer’s protocol, and as described previously^37^. The P1 MI samples (P1MId3_1, P1MId3_2, P1MId7_1, P1MId7_2) and sham samples (P1 sham and P8 sham) were from our previously study ^37^. We additionally performed spatial transcriptome analysis on P8 MI hearts at days 3 and 7 post-MI (P8MId3_1, P8MId3_2, P8MId7).

Briefly, mouse hearts were dissected and immediately embedded in a tissue embedding mold filled with OCT and placed in a bath of isopentane and liquid nitrogen. OCT-embedded heart tissue blocks were cryosectioned in a cryostat to generate appropriately sized sections for Visium Spatial slides. 10 µm sections at 200 µm below the ligation suture in MI heart or corresponding positions in Sham hearts were collected and placed on the Visium Spatial slides capture areas. Tissue sections on the Gene Expression Spatial slides were fixed in methanol and stained with Hematoxylin and Eosin. The stained tissue sections were imaged using Keyence BZ-X710. Heart sections were next permeabilized for 18 min followed by RNA reverse transcription. The optimized permeabilization time was determined using the Visium Spatial Tissue Optimization Kit (10xGenomics) according to the manufacturer’s protocol. Second strand cDNA was subsequently synthesized on tissue sections and was transferred to an Eppendorf tube after denaturation. The cDNA from the tissue slide that was spatially barcoded was next amplified via PCR and enzymatically fragmented. P5, P7, i7, and i5 sample indexes are added via End Repair, A-tailing, Adaptor ligation, and PCR to make the final sequencing library.

Sequencing was performed on an Illumina Nextseq 500 system using the 150 bp high output sequencing kit (Illumina), with the following pair-end sequencing settings: Read1—28 cycles, i5 index—10 cycles, i7 index—10 cycles, Read2—90 cycles.

### Spatial transcriptome data analysis

The Space Ranger Single-Cell Software Suit (https://support.10xgenomics.com/spatial-gene-expression/software/pipelines/latest/what-is-space-ranger) was used to perform sample demultiplexing, reads alignment, and to generate feature-spot matrices. The cDNA reads were aligned to the mm10/GRCm38 mRNA reference genome. H&E staining images were supplemented to Spatial Ranger for tissue detection, fiducial detection, and alignment of the spatial position of sequenced data points. Further analyses were performed using the Seurat R package v3.2, following the instruction (https://satijalab.org/seurat/v3.2/spatial_vignette.html).

Specifically, data normalization was performed using SCTransform, which builds regularized negative binomial models of gene expression to account for variance in sequencing depth across data points while preserving the biological spatial variance on tissue sections. Mapping statistics of each sample are shown in Figure. S1A.

To identify spatial niches, nine spatial datasets were normalized with SCTransform. Using the top 2000 identified variable features from each datasets, all nine datasets were prepped with the PrepSCTIntegration for consistent scaling. FindIntegrationAnchors was used to map common spatial niches between the nine datasets (including normalization.method = “SCT” and anchor.features set as the previously identified variable features). IntegrateData was used to combine the nine datasets. The dataset was then scaled and dimensionality reduced with the first 30 principal components for downstream analysis. Clusters were found using FindCluster with resolution of 0.7. Finally, the integrated data was visualized using RunTSNE to visualize the niches. Spatial localization of the niches was mapped using SpatialFeaturePlot.

### Cell type deconvolution

To map the spatial location of cardiac cell types in neonatal hearts, we first generated a scRNA-seq reference data by combining a cardiomyocyte-enriched snRNA-seq dataset (GSE130699 ^26^) with a scRNA-seq data that profiled non-cardiomyocytes populations (GSE153481^27^) of the neonatal hearts at regenerative and nonregenerative stages. To do that, top 3000 highly variable features across the datasets were selected using the SelectIntegrationFeatures.

Datasets were normalized with SCTransform. Using the 3000 identified features, the datasets were prepped with the PrepSCTIntegration for consistent scaling. FindIntegrationAnchors was used to map common cell types between the two datasets (including normalization.method = “SCT” and anchor.features set as the previously identified variable features). IntegrateData was used to combine the two datasets. The dataset was then scaled and dimensionality reduced with the first 30 principal components for downstream analyses. Finally, the integrated data was visualized using RunUMAP to assess the integration^67^.

We next deconvoluted the spatial transcriptome by integrating it with the combined scRNAseq reference data using the TransferData function in Seurat. This function implements an ‘anchor’-based integration workflow that enables a probabilistic transfer of annotations from a reference (scRNA-seq data) to a query (spatial transcriptome) data set. This analysis generated probability scores for each cell type at each capture spot, which correlated with cellular fraction. The spatial locations of each cell type were visualized using SpatialFeaturePlot in Seurat.

### Spatial trajectory analysis

A subset Seurat object was created for IZ, BZ, and RZ niches of MI hearts plus the RZ of P1 and P8 sham hearts (niches 0, 1, and 3). A metadata slot was created to merge the day_condition with the zone (called “location”). Pseudotime analysis was performed with Slingshot v2.12.0 using default parameters except for extend=“n” and P1 sham as the starting condition^68^. The minimum pseudotime value for each cell was extracted and used for visualization with ggplot2 v3.5.1 and ggridges v0.5.6. Peaks of ggridges plots were identified using purrr v1.0.2 and dplyr v1.1.4.

### CellChat analysis

CellChat (version 2.2.0) package was used to analyze the secreted protein communications. Previously identified niches and normalized gene expression data from the same stage after injury (ie. 3 days or 7 days post-injury) were used to create the CellChat analysis object^38^. All analysis was done using the secreted signaling database. The standard workflow was carried out to predict the major signaling inputs and outputs for each cell type. The significant signaling interactions were identified using “computeCommunProbPathway” function with the threshold of the p value = 0.05. Enriched signaling in the d3 object was found by isolating signaling pairs using the netVisual_bubble function with P1 as the max set. The difference between probabilities between different sources and targets was accounted for by summing the P1MId3 and P8MId3 probabilities for any given ligand-receptor pair (LR pair), regardless of source and target. To find P1-enriched LR pairs, the summed P8MID3 probability for every LR pair was subtracted from the summed P1MID3 probability. 38 LR pairs (38 ligands) with a positive difference were found to be P1 enriched (Table S3). Ligands with low expression or low receptor expression in our single cell reference were filtered to a list of 13 ligands used in further analysis.

### Isolation and culture of cardiac cells for scRNAseq

Neonatal cardiac cells were isolated from 1-2-day-old mouse pups following an adaptation of a previous protocol^26, 69^. Specifically, mouse pups were sterilized with 70% ethanol and euthanized by decapitation before surgically removing the heart. Atria from the heart were then removed, and the remaining ventricular tissue was washed in cold HBSS (Sigma-Aldrich T4049-100ML) and 20 mM HEPES (Sigma-Aldrich H4034-25G) and transferred to a separate vial containing Enzyme Solution (20 mM HEPES and 1.75mg/mL Trypsin (Gibco, 11564416) in HBSS). Heart tissue was digested at room temperature with gentle agitation using a magnetic stir bar set to 500 rpm. The supernatant was collected and replaced with fresh Enzyme Solution every 8 minutes and cells were filtered using a 100 µm strainer (NEST Scientific, 258367) and collected in cold FBS. This process was repeated until the heart tissue were fully digested.

Following digestion, the collected cells were centrifuged at 300 x g for 10 minutes at 4°C. The plates were seeded in a 12-well plate coated with a 0.1% gelatin (Sigma-Aldrich, G9391-100G) in dH2O at a density of 500,000 cells per well with DMEM (Corning, 10-017-CV) with 10% FBS and 1% Penicillin/Streptomycin solution (Corning, 30-002-CI). After 24 hours, the media was replaced with 3% FBS and 1% Penicillin/Streptomycin solution in DMEM with recombinant proteins at concentrations listed below. Cells were collected 24 hours after recombinant protein treatments for scRNA sequencing.

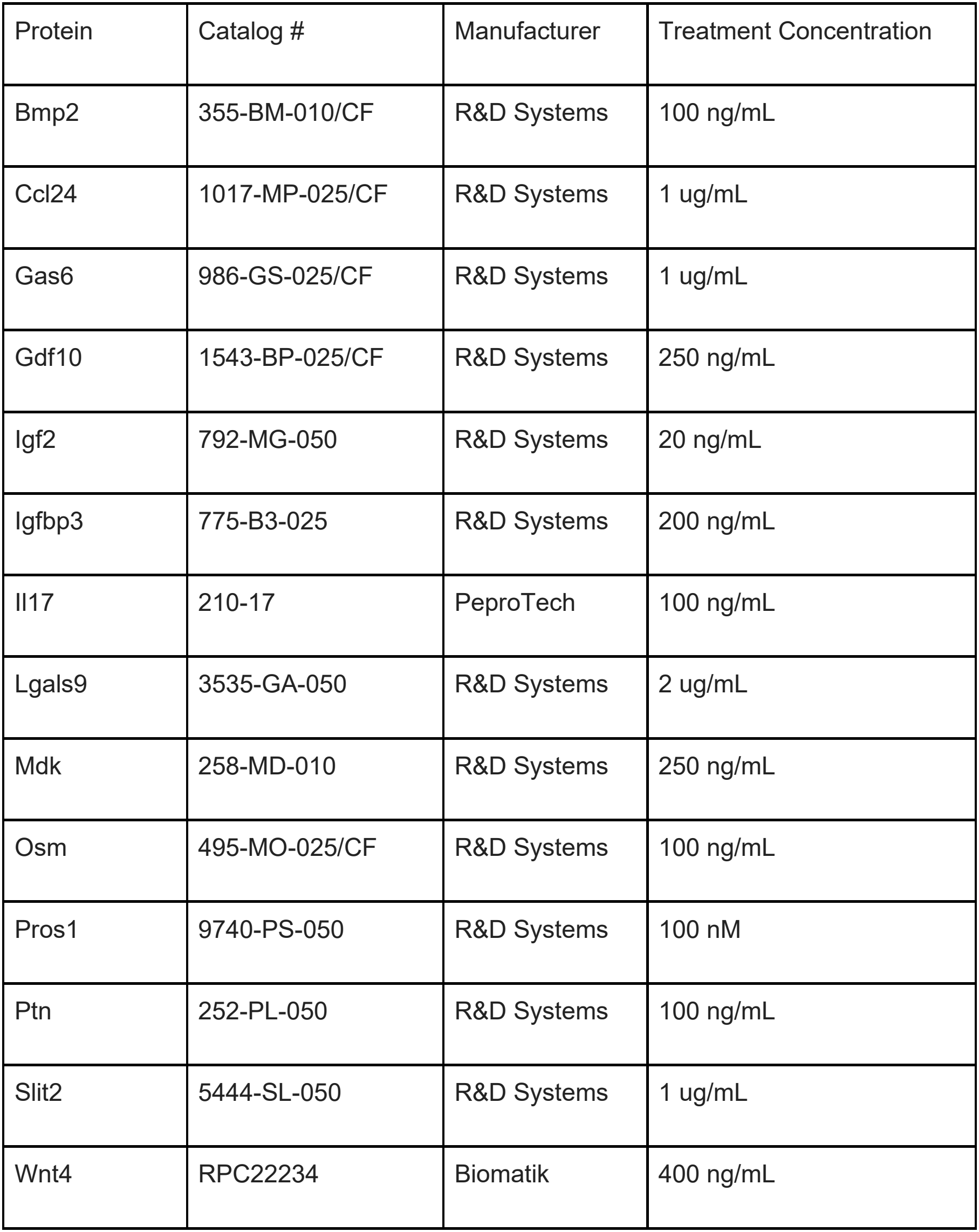

| Protein | Catalog # | Manufacturer | Treatment Concentration |
|---|---|---|---|
| Bmp2 | 355-BM-010/CF | R&D Systems | 100 ng/mL |
| Ccl24 | 1017-MP-025/CF | R&D Systems | 1 ug/mL |
| Gas6 | 986-GS-025/CF | R&D Systems | 1 ug/mL |
| Gdf10 | 1543-BP-025/CF | R&D Systems | 250 ng/mL |
| Igf2 | 792-MG-050 | R&D Systems | 20 ng/mL |
| Igfbp3 | 775-B3-025 | R&D Systems | 200 ng/mL |
| Il17 | 210-17 | PeproTech | 100 ng/mL |
| Lgals9 | 3535-GA-050 | R&D Systems | 2 ug/mL |
| Mdk | 258-MD-010 | R&D Systems | 250 ng/mL |
| Osm | 495-MO-025/CF | R&D Systems | 100 ng/mL |
| Pros1 | 9740-PS-050 | R&D Systems | 100 nM |
| Ptn | 252-PL-050 | R&D Systems | 100 ng/mL |
| Slit2 | 5444-SL-050 | R&D Systems | 1 ug/mL |
| Wnt4 | RPC22234 | Biomatik | 400 ng/mL |

### Multiplex single-cell RNA sequencing—sample and library preparation

To obtain single-cell suspensions of protein-treated cells, cultured cells were treated with Accutase (Sigma-Aldric, A6964-100ML) for 5 minutes at 37°C. To improve downstream capture efficiency and data quality, dead cells were depleted from cell suspensions using the Dead Cell Removal Kit (Miltenyi Biotec, 130-090-101) according to the manufacturer’s instructions. Approximately 0.5 × 10^6^ cells were incubated with magnetic beads that bind to dead cells, which were then removed via magnetic separation using MS columns. Following dead cell removal, the enriched viable cell suspensions were counted and viability confirmed to exceed 90%.

Remaining viable, single cells were suspended in PBS with 2% BSA at a final concentration of ∼1,500 cells/µL in each treatment group. Cells, reagents (10xGenomics, PN-1000780), gel beads (10xGenomics, 2001127), and partitioning oil (10xGenomics, 2001213) were loaded into the GEM-X 5’ OCM Chip (10xGenomics, 2001100) for the scRNAseq experiment. Approximately 8,250 cells were loaded per lane to capture approximately 5,000 cells per treatment group. Chip was loaded to the Chromium Controller (10xGenomics) to generate Gel Bead-In-Emulsions (GEMs). One group of GEMs were generated from 4 separate lanes. 4 sets of these combined-lane GEMs were pooled for library preparation according to manufacturer’s instructions. After reverse transcription using GEM-RT incubation protocol, GEMs were broken with recovery reagent (10xGenomics, 220016), cDNA was purified with DynaBeads MyOne Silane beads (Thermo Scientific, 37002D), amplified with PCR for 12 cycles, and further purified with SPRIselect reagent (Beckman Coulter, B23318). Quality control of recovered PCR product was performed on a Tapestation (Agilent) with D5000 high sensitivity screentapes (Agilent, 5067-5592), and cDNA yield was measured by Qubit DNA high sensitivity assay (Invitrogen, Q32854). After fragmentation, end-repair, A-tailing and size selection purification, cDNA was ligated with an adaptor and subsequently purified with SPRIselect reagents. Libraries were amplified using PCR with sample indexes from Dual Index Kit TT Set A (10xGenomics, PN-1000215), for a total of ∼12 sample index cycles, as estimated from original cDNA yield using Qubit assay. Final PCR products were subjected to double-sided size selection with SPRIselect reagents. Library quality control was performed on the Tapestation (Agilent) with D1000 screentapes (Agilent, 5067-5582), and library yield was quantified by Qubit DNA high sensitivity assay.

### Multiplex single-cell RNA sequencing—data analysis

Four libraries from the four sets of GEMs produced by two OCM (On-Chip Multiplexing) chips were pooled and sequenced by Admera Health on a NovaSeq X plus (Illumina) using 150 × 2 chemistry using a 10B flow cell. The resulting FASTQ files were processed with Cell Ranger (v9.0.1). Gene expression data were aligned to the GRCm39 (2024-A) genome, and samples were demultiplexed and processed with the cellranger multi pipeline, and more specifically, the OCM workflow. The resulting demultiplexed gene matrices were imported into Seurat (v5.0) in R for downstream analysis. We calculated the distribution of detected genes per cell in each treatment group and removed cells that had fewer than 500-900 detected genes. We also removed cells with more than 25% of the transcripts coming from mitochondrial genes. Doublets were identified using DoubletFinder v2.0.6 and removed from downstream analysis. After quality filtering and removing unwanted cells from the dataset, we normalized the data by the total expression, multiplied by a scale factor of 10,000 and log-transformed the result. All treatment groups were then integrated using IntegrateData. Briefly, we identified the top 2000 variable features for each individual dataset. We then identified integration anchors using the FindIntegrationAnchors function. We used default parameters and dimensions 1 to 30 to find anchors. We then passed these anchors to the IntegrateData function to generate the integrated Seurat object. Cluster marker genes were identified using the “FindAllMarkers” function with default parameters, and the cell type of each cluster was identified based on the top highly expressed genes for each cluster. Atrial cardiomyocytes were removed using the “subset” function.

### Transcriptome responses of each recombinant ligand treatment—machine learning analysis

To ensure training datasets and testing datasets have the same data format, we used Seurat’s anchor-based integration to combine individual protein-treated scRNAseq dataset with training datasets comprising our previously published cardiomyocyte-enriched snRNAseq (GSE130699 ^26^) and scRNA-seq data that profiled non-cardiomyocytes populations (GSE153481^27^). For the training reference datasets, samples from P1MI and P8MI hearts at both day 1 and day 3 post-MI were used. Each reference and protein-treated dataset was individually normalized using NormalizeData () and top 2000 variable genes were identified using FindVariableFeatures (). FindIntegrationAnchors was used to map common cell types across datasets with anchor.features set as the 2000 variable features. IntegrateData was used to generate a combined dataset, which was subsequently scaled and dimensionality reduced with the first 30 principal components.

To generate training datasets, we extracted P1 and P8 gene expression from the data slot in the Integrated Assay of the integrated dataset. We prepared these training datasets for cardiomyocyte, fibroblast, and endothelial clusters separately. We also extracted gene expression from the previously annotated CM4 and CM5 cells from the cardiomyocyte-enriched dataset to generate training sets for CM4 and CM5. We similarly extracted testing datasets from the integrated object for cardiomyocyte, fibroblast and endothelial cell clusters.

For each cell population, we use the gene expression matrix to construct supervised learning datasets in which cells were represented by all measured genes and labeled by their reference sample identity (P1 or P8). We trained a LightGBM classifier separately for each cell type. For internal validation, the reference data were randomly split into training and testing subsets (80/20 split) and performance was evaluated on the held-out subset using standard classification metrics. The final classifier was then retrained on the full reference dataset and applied to the recombinant protein-treated cells after matching the treatment matrix to the same gene feature space. This predicted, for each treated cell, a probability that the cell belongs in the P1 class (or 1-p that the cell belongs in the P8 class.) Treatment-level responses were quantified as the proportion of cells classified as P1-like and the average P1 probability with each treatment.

### Transcriptome responses of each recombinant ligand treatment—module score analysis

We generated cell type-specific gene sets for 1) injury induced genes specific to P1 and 2) injury induced genes specific to P8 for CMs, FBs, and ECs. To generate gene sets, FindMarkers function in Seurat was used to first compare P1 MI cells to P1 sham cells and P8 MI cells to P8 sham cells from the integrated scRNA reference dataset. Genes induced by MI were identified based on cutoffs of log2FC > 0.25 and adjusted p-value < 0.01; this was performed for P1 and P8 separately, generating two gene lists. Then the two gene lists are cross compared to identified genes that are only upregulated in P1, but P8, to be included in gene set 1 and those that are exclusively upregulated in P8 for gene set 2. For calculating aggregated expression of these gene sets in protein-treated scRNAseq data, we used AddModuleScore function in Seurat to generate module scores for individual cells in the corresponding cell type. Module scores across individual cells in each protein-treated group were compared to a combined control of BSA- and Media-treated cells in the cell type of interest using the wilcox.test function (alternative = “greater” for P1 specific scores and alternative = “less” for P8 specific scores) to calculate significant scores where p.value < 0.0001 were denoted as significant.

### Cardiomyocyte Cell Cycle Activity Assay

Murine cardiomyocytes were isolated from P1-2 neonatal hearts and prepared into single cell suspension as previously mentioned^26, 69^. Briefly, cardiac tissue was digested with Enzyme Solution consisting of 20 mM HEPES and 1.75mg/mL Trypsin (Gibco, 11564416) in HBSS at room temperature with gentle agitation using a magnetic stir bar set to 500 rpm. Cells were spun at 300xg for 10 minutes and resuspended in DMEM media with 10% FBS. After, the single-cell suspension was plated in a 10cm petri dish and left in an incubator for 1hr at 37C in 5% CO2 to enrich for cardiomyocytes. Cardiomyocytes were extracted from the plate and replated in a 96-well plate at a density of 30,000 cells per well. After 24hrs, cells were washed with DMEM media in 3% FBS and 1% Penicillin/Streptomycin. Cells were then plated in 3% FBS with 3:1 ratio of DMEM/M199 media and recombinant proteins: Ccl24 (R&D Systems, 1017-MP-025/CF, 0.5 ug/mL (L), 1 ug/mL(M), 2ug/mL(H)), Il17a (PeproTech, 210-17-100UG, 50ng/mL(L), 100ng/mL(M), 200ng/mL(H)), and Osm (R&D Systems, 495-MO-025, 50ng/mL(L), 100ng/mL(M), 200ng/mL(H)). Cells treated with 200ng/mL BSA (Alfa Aesar, J64944-18) were used as controls. After 24hrs, cardiomyocytes were retreated with recombinant proteins and 10µM 5-ethynyl-2-deoxyuridine (EdU). 24 hrs after Edu labeling, cardiomyocytes were fixed in 4% paraformaldehyde (PFA). Cell cycle activity was assessed by immunocytochemistry using Hoechst (1:1000; BD, 561908), cardiac Troponin T (1:250; Abcam, ab47003) and EdU (Lumiprobe, 10540) click-it reaction as described previously^26, 27^.

### Fibroblast Activation Assay

Murine cardiac cell isolation was performed as described above. To enriched cardiac fibroblasts, cell suspensions were plated in a 10cm petri dish in a 37C incubator for 1hr. After incubation, fibroblasts are attached on the plate, whereas other cell types, including cardiomyocytes, are in suspension and were subsequently removed by washing. 48 hours after culture, fibroblasts reach roughly 50-70% confluency and were removed from the plate by Accutase (Sigma-Aldric, A6964-100ML) treatment for 3 min at 37C. Cells were resuspended in DMEM media with 10% FBS and 1% Penicillin/Streptomycin and plated in a 96-well plate at a density of 15,000 cells per well. 24 hrs after seeding, cells were washed in serum-free DMEM media in 1% penicillin/streptomycin and treated with recombinant proteins: Ccl24 (R&D Systems, 1017-MP-025/CF, 0.5 ug/mL(L), 1 ug/mL(M), 2ug/mL(H)); Il17a (PeproTech, 210-17-100UG, 50ng/mL(L), 100ng/mL(M), 200ng/mL(H)); Osm (R&D Systems, 495-MO-025, 50ng/mL(L), 100ng/mL(M), 200ng/mL(H)); or 200ng/mL BSA (Alfa Aesar, J64944-18)) with or without TGFb (50µg/mL; PeproTech, 100-21C-100UG). 36 hrs later, fibroblasts were retreated with recombinant proteins with or without TGFb. After another 36hrs, cells were fixed in 4% PFA. Immunocytochemistry was performed using antibodies against Vimentin (1:250; Abcam, ab92547) and fibroblast activation marker Acta2 (1:250; Abcam, ab5694).

### Endothelial Tube Formation Assay

Human umbilical vein endothelial cells (HUVEC) were plated on a 10cm petri dish and starved with EC-basal medium 2 (EBM-2) 24hrs before the experiment. 96-well plates were treated with Matrigel (Corning, 354230) at 50µL per well at 4C overnight. 96-well plates with Matrigel were placed in incubator prior to seeding HUVEC cells for 30min-1hr to solidify Matrigel. HUVECs were removed from petri dish after washing in 1X PBS, placed in an incubator with Trypsin for 3 min at 37C in 5% CO2, and centrifuged at 600 x g for 6 min. Cells were seeded at a density of 10,000 cells per well in EBM-2 media with recombinant proteins added at the time of seeding.

Recombinant proteins and concentrations include: Ccl24 (R&D Systems, 1017-MP-025/CF, 0.5 ug/mL (L), 1 ug/mL (M), 2ug/mL (H)); Il17a (PeproTech, 210-17-100UG, 50ng/mL (L), 100ng/mL (M), 200ng/mL (H)); Osm (R&D Systems, 495-MO-025, 50µg/mL (L), 100ng/mL (M), 200ng/mL (H)). Cells treated with 200ng/mL BSA (Alfa Aesar, J64944-18) were used as controls. Cells were then left in incubator for 8 hours at 37C in 5% CO2 to allow tube formation. After 8 hours, cells were washed in PBS and stained with Calcein AM for 20 min (1:2000; ThermoFisher L3224) to assess tube formation by immunofluorescence. Endothelial tube formation was quantified by Angiogenesis Analyzer on ImageJ, where loops (closed circles) and junctions (branch points for tube formation) was quantified.

### In vivo recombinant protein treatment

Wildtype C57BL/6 mice underwent MI surgery by LAD ligation at P7. Mice were injected with a combination of recombinant protein Osm (25ng/g), Il17a (25ng/g), and Ccl24 (25ng/g) by intraperitoneal injection within 12 hours after surgery. Injections were administered daily for 7 days after injury.

### Transthoracic Echocardiography

Cardiac function was evaluated by two-dimensional transthoracic echocardiography on conscious mice using a Vevo 2100 imaging system, as previously reported ^69^. Fractional shortening (FS) and ejection fraction (EF) were used as indices of cardiac contractile function. M-mode tracings were used to measure the left ventricle (LV) internal diameter at end diastole (LVIDd) and end systole (LVIDs). Three measurements of (LVIDd) and (LVIDs) were captured to obtain FS and EF. Three measurements of the diastolic and systolic endocardial area were traced and averaged to capture the volume of the LV at diastole and systole. Measurements were captured using the Vevo Labs Software.

### Immunohistochemistry

Postnatal mouse hearts were fixed in 4% PFA (Electron Microscopy Sciences, 15710) in PBS (Sigma, D8537), embedded in O.C.T Compound (Fisher Healthcare, 23730571), and sectioned at 10µm thickness. For immunofluorescent staining, cryosections were air-dried for 10 min at room temperature and fixed with 4% PFA for 10 min. Section slides were then washed twice with PBS and permeabilized with 0.3% Triton X-100 (Fisher Scientific, BP151-500) in PBS for 10 min. Sections were then blocked in 5% goat serum (Sigma, G9023) /1% BSA (Alfa Aesar, J64944-18) /0.3% Triton X-100/PBS blocking solution for 1hr and stained with the indicated primary antibodies prepared in blocking solution at 4C overnight using the following dilutions: WGA (Invitrogen, W32464, 1:100), Emcn (Abcam, AB106100, 1:250), pH3 (Cell Signaling Technology, 9701S, 1:200), cTnni (Abcam, AB47003, 1:250). Sections were subsequently washed with 1X PBS three times (5 min for each wash) and incubated with corresponding secondary antibodies conjugated to Alexa Fluor 488 (Invitrogen, A11008, 1:500) or 647 (Invitrogen, A78947, 1:500) prepared in blocking solution at room temperature for 2hr. After secondary antibody incubation, sections were washed with 1X PBS, incubated with Hoechst (Thermo Scientific, 62249, 1:2000) in PBS at room temperature for 10 min, and washed twice with PBS before mounting. Images were obtained using a Molecular Devices ImageXpress Pico Automated Cell Imaging System.

### Quantification of Fibrosis Analysis

Quantification of fibrosis was performed on transverse sections stained with Wheat Germ Agglutinin (WGA; Invitrogen, W32464, 1:200) and cTnI (Abcam, AB47003, 1:250). The freehand selection tool in ImageJ software (https://imagej.nih.gov/ij/) was used to trace the cellular boundary of WGA staining in the myocardium lacking cTnI (infarct region), and the area was measured in square pixels and normalized to the size of the total heart section. Animals (n=5-8) were sectioned and three sections from each animal were imaged, analyzed and averaged.

### Quantification of Angiogenesis Analysis

Quantification of angiogenesis was performed on transverse sections stained with Emcn (Abcam, AB106100, 1:250) and cTnI (Abcam, AB47003, 1:250). The freehand selection tool in ImageJ software was used to trace the area of injured plus border tissue based on the lack of cTnI signal, and the area was measured (Analysis -> Measure). Mean fluorescent intensity (MFI) of Emcn was normalized to the infarct area size to get the % MFI, which was plotted in Figure 5J. Animals (n=3) were sectioned and three sections from each animal was analyzed.

### Data availability

All data presented in this study are available in the main text or the supplementary materials. Raw scRNA-seq data and spatial transcriptomics generated during this study are available upon request. Data used in this study also include publicly available dataset GSE163629, GSE130699, GSE153481, GSE307310, GSE280373^37,16, 26, 27, 51^.

## Acknowledgments

We thank Dr. Eric N. Olson from UT Southwestern for supporting the Spatial Transcriptome studies of the three P8 samples, Dr. Xiao Li from Texas Heart Institute for technical advice on spatial transcriptomics data analysis, and Dr. Marc Elosua Bayes, Kyle Kimler, and Rose Hedderman from the Cell Discovery Network team at Boston Children’s Hospital for discussions of single cell data analyses; This work was supported by the John S. LaDue Memorial Fellowship at Harvard Medical School awarded to E.T.P., NIH T32 NRSA postdoctoral fellowship awarded to K. B., and K99/R00 HL153683 and Boston Children’s Hospital start-up funds awarded to M. C.

## Author Contributions

S.M., E.T.P., K.B., and D.J.Y., M.C. designed and performed experiments; S.M., E.T.P., K.B., and M.C performed data analyses; E.N.O. supported spatial transcriptomic sequencing; S.M., E.T.P. and M.C wrote the manuscript.

## Declaration of Interests

The authors declare no competing interests.

## Notes

### Competing Interest Statement

The authors have declared no competing interest.

