## Supplemental materials for "Cell type-specific decoding of microenvironmental signaling in mammalian heart regeneration"

*Corresponding author: E-mail: Miao.Cui@Childrens.Harvard.edu

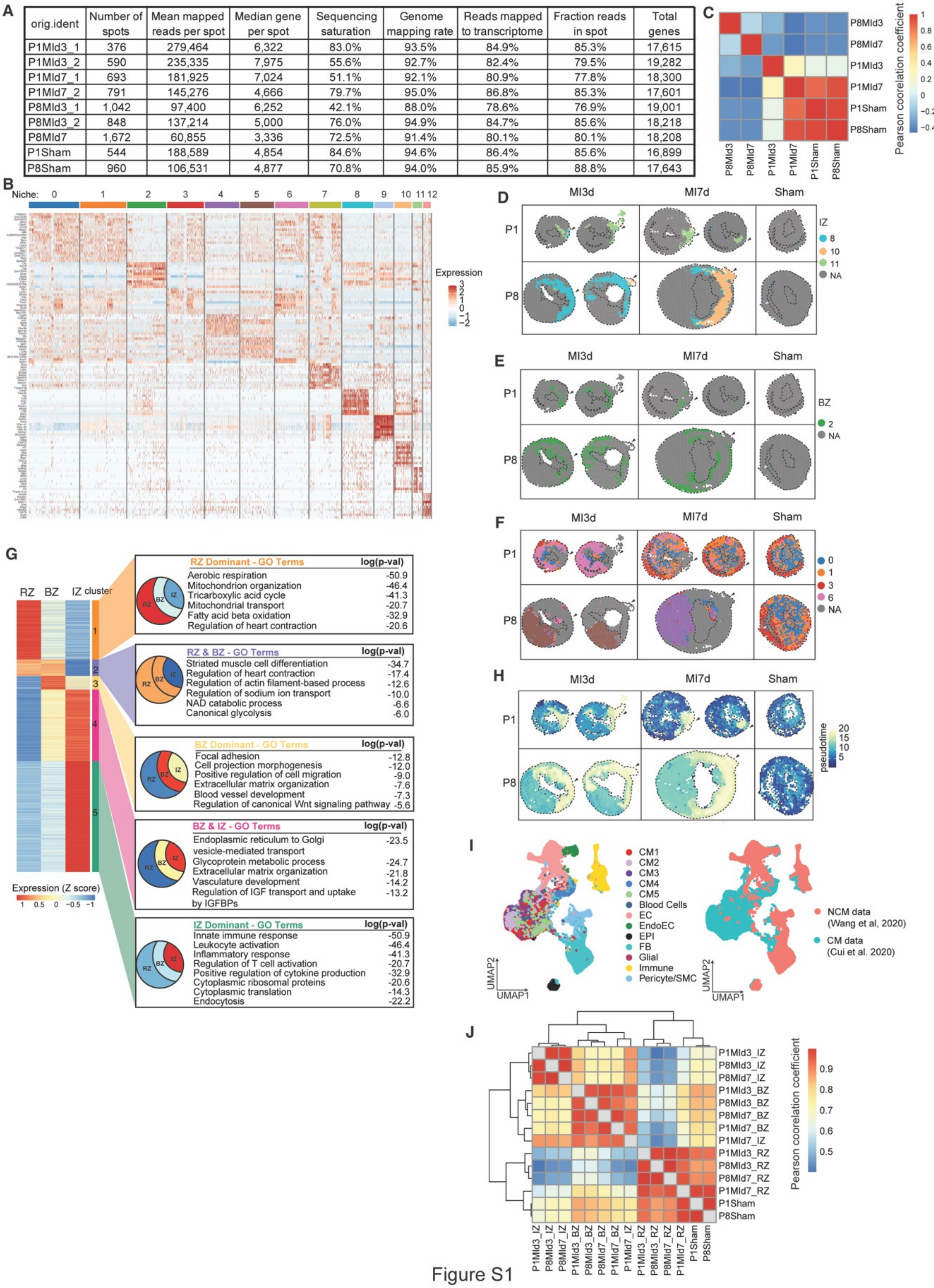

**A**

| orig.ident | Number of spots | Mean mapped reads per spot | Median gene per spot | Sequencing saturation | Genome mapping rate | Reads mapped to transcriptome | Fraction reads in spot | Total genes |
|---|---|---|---|---|---|---|---|---|
| P1MId3_1 | 376 | 279,464 | 6,322 | 83.0% | 93.5% | 84.9% | 85.3% | 17,615 |
| P1MId3_2 | 590 | 235,335 | 7,975 | 55.6% | 92.7% | 82.4% | 79.5% | 19,282 |
| P1MId7_1 | 693 | 181,925 | 7,024 | 51.1% | 92.1% | 80.9% | 77.8% | 18,300 |
| P1MId7_2 | 791 | 145,276 | 4,666 | 79.7% | 95.0% | 86.8% | 85.3% | 17,601 |
| P8MId3_1 | 1,042 | 97,400 | 6,252 | 42.1% | 88.0% | 78.6% | 76.9% | 19,001 |
| P8MId3_2 | 848 | 137,214 | 5,000 | 76.0% | 94.9% | 84.7% | 85.6% | 18,218 |
| P8MId7 | 1,672 | 60,855 | 3,336 | 72.5% | 91.4% | 80.1% | 80.1% | 18,208 |
| P1Sham | 544 | 188,589 | 4,854 | 84.6% | 94.6% | 86.4% | 85.6% | 16,899 |
| P8Sham | 960 | 106,531 | 4,877 | 70.8% | 94.0% | 85.9% | 88.8% | 17,643 |



| RZ Dominant - GO Terms | log(p-val) |
|---|---|
| Aerobic respiration | -50.9 |
| Mitochondrion organization | -46.4 |
| Tricarboxylic acid cycle | -41.3 |
| Mitochondrial transport | -20.7 |
| Fatty acid beta oxidation | -32.9 |
| Regulation of heart contraction | -20.6 |

| RZ & BZ - GO Terms | log(p-val) |
|---|---|
| Striated muscle cell differentiation | -34.7 |
| Regulation of heart contraction | -17.4 |
| Regulation of actin filament-based process | -12.6 |
| Regulation of sodium ion transport | -10.0 |
| NAD catabolic process | -6.6 |
| Canonical glycolysis | -6.0 |

| BZ Dominant - GO Terms | log(p-val) |
|---|---|
| Focal adhesion | -12.8 |
| Cell projection morphogenesis | -12.0 |
| Positive regulation of cell migration | -9.0 |
| Extracellular matrix organization | -7.6 |
| Blood vessel development | -7.3 |
| Regulation of canonical Wnt signaling pathway | -5.6 |

| BZ & IZ - GO Terms | log(p-val) |
|---|---|
| Endoplasmic reticulum to Golgi vesicle-mediated transport | -23.5 |
| Glycoprotein metabolic process | -24.7 |
| Extracellular matrix organization | -21.8 |
| Vasculature development | -14.2 |
| Regulation of IGF transport and uptake by IGFBPs | -13.2 |

| IZ Dominant - GO Terms | log(p-val) |
|---|---|
| Innate immune response | -50.9 |
| Leukocyte activation | -46.4 |
| Inflammatory response | -41.3 |
| Regulation of T cell activation | -20.7 |
| Positive regulation of cytokine production | -32.9 |
| Cytoplasmic ribosomal proteins | -20.6 |
| Cytoplasmic translation | -14.3 |
| Endocytosis | -22.2 |



Figure S1

**Figure S1. Spatial transcriptomics delineate transcriptional changes in ischemic zone (IZ), border zone (BZ) and remote zone (RZ) tissue of regenerative and nonregenerative hearts after MI, related to Figure 1.**

A. Mapping statistics of spatial sequencing results.

B. Heatmap showing expression of top markers of each molecular niche.

C. Transcriptomic similarity shown as Pearson Correlation Coefficient of averaged transcriptomes across all spatial spots, showing that P1 hearts at day (d) 7 post-MI share the highest similarity to sham hearts.

D. Spatial distribution of niches 8, 10, and 11 in P1 and P8 hearts at d3 and d7 post MI along with sham samples, depicting their localization to the ischemic zone (IZ) tissue in MI hearts.

E. Spatial distribution of niche 2 in P1 and P8 hearts at d3 and d7 post-MI along with sham samples, depicting their localization to the border zone (BZ) tissue in MI hearts.

F. Spatial distribution of niches 0, 1, 3, and 6 in P1 and P8 hearts at d3 and d7 post MI along with sham samples, depicting their localization to the remote zone (RZ) tissue and corresponding regions in sham hearts.

G. Heatmap showing K-mean clustering of genes differentially expressed in at least one comparison between RZ, BZ, and IZ. Five clusters are identified with their enriched GO terms shown to right.

H. Spatial distribution of predicted pseudotime in P1 and P8 hearts at d3 and d7 post-MI along with sham samples.

I. UMAP showing data integration of previously published cardiomyocyte-enriched single-nucleus datasets[26] and non-cardiomyocytes-enriched single cell datasets [27]. Cell type clusters are shown to left and data source breakdown is shown to right.

J. Pearson Correlation Coefficient of cell type composition in IZ, BZ, and RZ of P1 and P8 hearts along with sham niches.

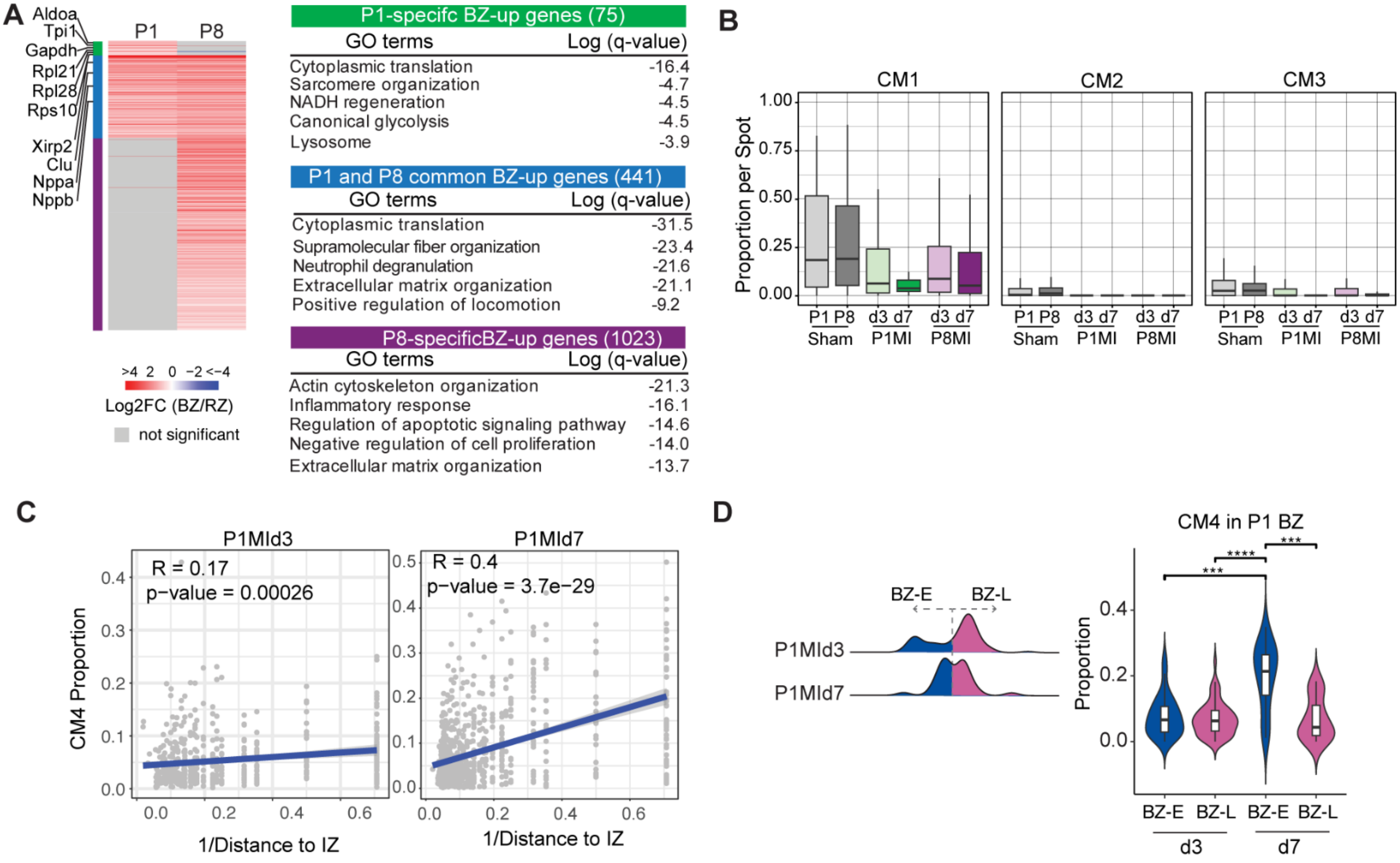



P1-specifc BZ-up genes (75)

| GO terms | Log (q-value) |
| --- | --- |
| Cytoplasmic translation | -16.4 |
| Sarcomere organization | -4.7 |
| NADH regeneration | -4.5 |
| Canonical glycolysis | -4.5 |
| Lysosome | -3.9 |

P1 and P8 common BZ-up genes (441)

| GO terms | Log (q-value) |
| --- | --- |
| Cytoplasmic translation | -31.5 |
| Supramolecular fiber organization | -23.4 |
| Neutrophil degranulation | -21.6 |
| Extracellular matrix organization | -21.1 |
| Positive regulation of locomotion | -9.2 |

P8-specificBZ-up genes (1023)

| GO terms | Log (q-value) |
| --- | --- |
| Actin cytoskeleton organization | -21.3 |
| Inflammatory response | -16.1 |
| Regulation of apoptotic signaling pathway | -14.6 |
| Negative regulation of cell proliferation | -14.0 |
| Extracellular matrix organization | -13.7 |



Figure S2

**Figure S2. Border zone response in regenerative and nonregenerative hearts after MI, related to Figure 2.**

A. Heatmap showing upregulated genes specifically in the BZ of P1 hearts, specifically in P8 BZ, or in both P1 and P8 BZs, compared to corresponding RZ. Representative genes are depicted and their enriched GO pathways are shown to right.

B. Cell type deconvolution showing proportion of predicted CM1, CM2 and CM3 cells in P1 and P8 BZ at d3 and d7 post MI and corresponding sham niches.

C. Scatter plot showing correlation between CM4 proportion in each spatial spot and their distances (number of spatial spots) to IZ. Y-axis shows predicted CM4 proportions per spot. X-axis shows 1/distance to the closest IZ spot. Spearman correlation coefficient (R) values and P values are depicted.

D. CM4 proportion in the subregions (BZ-E and BZ-L) of P1 BZ at d3 and d7 post-MI.

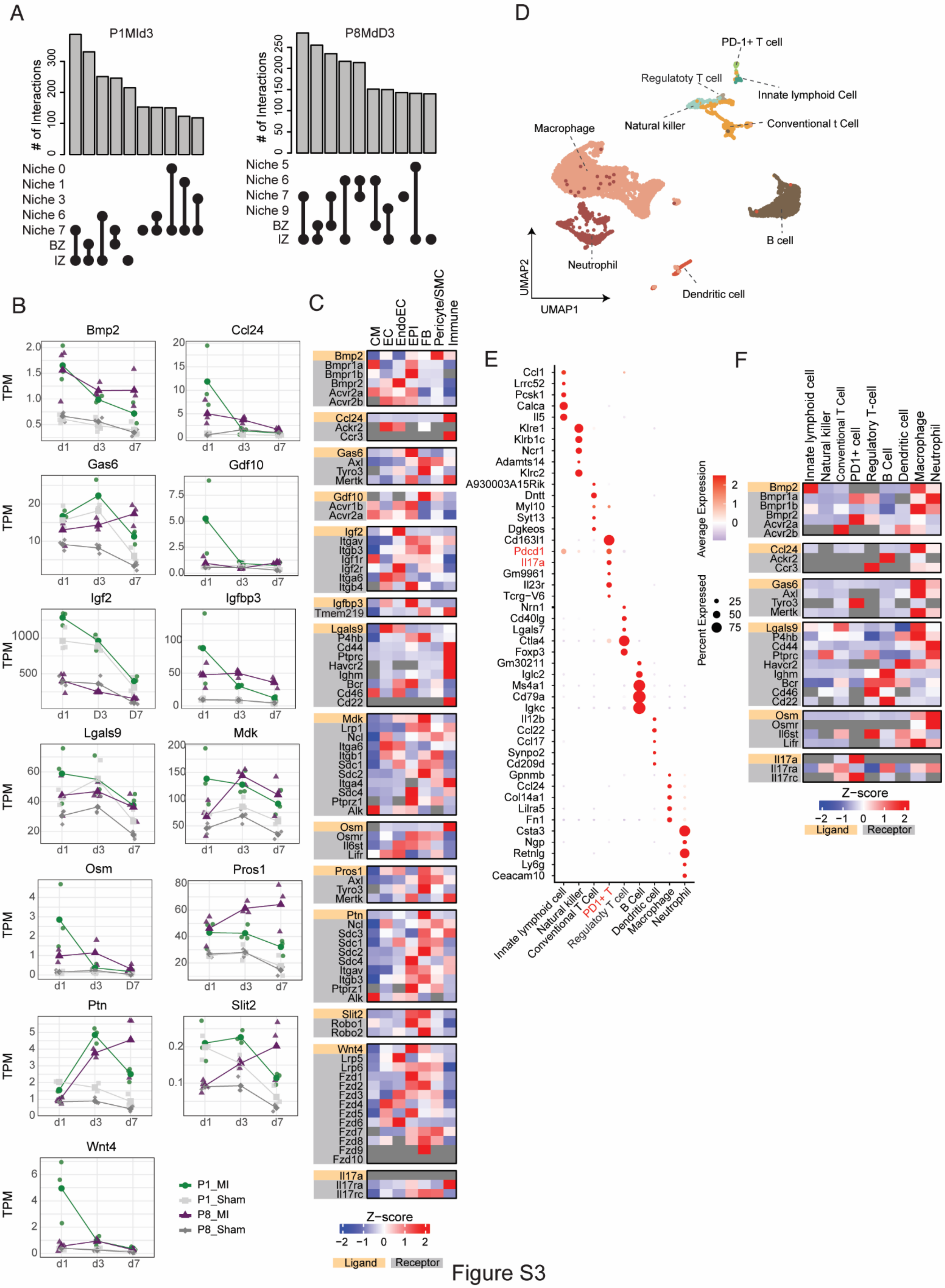

A
P1MId3
# of Interactions
0 100 200 300
Niche 0
Niche 1
Niche 3
Niche 6
Niche 7
BZ
IZ
P8MdD3
# of Interactions
0 50 100 150 200 250
Niche 5
Niche 6
Niche 7
Niche 9
BZ
IZ
B
Bmp2
TPM
2.0 1.5 1.0 0.5
d1 d3 d7
Ccl24
20 15 10 5 0
d1 d3 d7
Gas6
TPM
20 10
d1 d3 d7
Gdf10
7.5 5.0 2.5 0.0
d1 d3 d7
Igf2
TPM
1000 500
d1 D3 D7
Igfbp3
100 50 0
d1 d3 d7
Lgals9
TPM
60 40 20
d1 d3 d7
Mdk
200 150 100 50
d1 d3 d7
Osm
TPM
4 3 2 1 0
d1 d3 D7
Pros1
80 60 40 20
d1 d3 d7
Ptn
TPM
5 4 3 2 1 0
d1 d3 d7
Slit2
0.2 0.1
d1 d3 d7
Wnt4
TPM
6 4 2 0
d1 d3 d7
P1_MI
P1_Sham
P8_MI
P8_Sham
C
CM
EC
EndoEC
EPI
FB
Pericyte/SMC
Immune
Bmp2
Bmpr1a
Bmpr1b
Bmpr2
Acvr2a
Acvr2b
Ccl24
Ackr2
Ccr3
Gas6
Axl
Tyro3
Mertk
Gdf10
Acvr1b
Acvr2a
Igf2
Itgav
Itgb3
Igf1r
Igf2r
Itga6
Itgb4
Igfbp3
Tmem219
Lgals9
P4hb
Cd44
Ptprc
Havcr2
Ighm
Bcr
Cd46
Cd22
Mdk
Lrp1
Ncl
Itga6
Itgb1
Sdc1
Sdc2
Itga4
Sdc4
Ptprz1
Alk
Osm
Osmr
Il6st
Lifr
Pros1
Axl
Tyro3
Mertk
Ptn
Ncl
Sdc3
Sdc1
Sdc2
Sdc4
Itgav
Itgb3
Ptprz1
Alk
Slit2
Robo1
Robo2
Wnt4
Lrp5
Lrp6
Fzd1
Fzd2
Fzd3
Fzd4
Fzd5
Fzd6
Fzd7
Fzd8
Fzd9
Fzd10
Il17a
Il17ra
Il17rc
Z-score
−2 −1 0 1 2
Ligand
Receptor
D
PD-1+ T cell
Regulatoty T cell
Innate lymphoid Cell
Natural killer
Conventional t Cell
Macrophage
Neutrophil
B cell
Dendritic cell
UMAP2
UMAP1
E
Ccl1
Lrrc52
Pcsk1
Calca
Il5
Klre1
Klrb1c
Ncr1
Adamts14
Klrc2
A930003A15Rik
Dntt
Myl10
Syt13
Dgkeos
Cd163l1
Pdcd1
Il17a
Gm9961
Il23r
Tcrg−V6
Nrn1
Cd40lg
Lgals7
Ctla4
Foxp3
Gm30211
Iglc2
Ms4a1
Cd79a
Igkc
Il12b
Ccl22
Ccl17
Synpo2
Cd209d
Gpnmb
Ccl24
Col14a1
Lilra5
Fn1
Csta3
Ngp
Retnlg
Ly6g
Ceacam10
Innate lymphoid cell
Natural killer
Conventional T Cell
PD1+ T
Regulatoty T cell
B Cell
Dendritic cell
Macrophage
Neutrophil
Average Expression
2 1 0
Percent Expressed
25
50
75
F
Innate lymphoid cell
Natural killer
Conventional T Cell
PD1+ cell
Regulatory T-cell
B Cell
Dendritic cell
Macrophage
Neutrophil
Bmp2
Bmpr1a
Bmpr1b
Bmpr2
Acvr2a
Acvr2b
Ccl24
Ackr2
Ccr3
Gas6
Axl
Tyro3
Mertk
Lgals9
P4hb
Cd44
Ptprc
Havcr2
Ighm
Bcr
Cd46
Cd22
Osm
Osmr
Il6st
Lifr
Il17a
Il17ra
Il17rc
Z−score
−2 −1 0 1 2
Ligand
Receptor


Figure S3

**Figure S3. Ligand-receptor interactions within the regenerative tissue microenvironment, related to Figure 3.**

A. Top 10 most abundant ligand-receptor interactions between spatial niches predicted by CellChat analysis in P1 and P8 hearts at day (d) 3 post-MI.

B. Expression levels in transcripts per million reads (TPM) of P1-enriched ligands in P1 and P8 hearts at d1, d3 and d7 post MI or sham. Data are from bulk-tissue RNAseq from [63].

C. Expression of P1-enriched ligands and their receptors in individual cardiac cell types from integrated scRNAseq data in Figure S1I.

D. UMAP showing immune cell clusters from P1 hearts at d7 post-MI. Data from [14]

E. Heatmap showing expression of top 5 marker genes in each immune cell types. Pdcd1 (encoding PD-1) and Il17a are among the top markers of PD1+ T cells. Expression shown in z-score.

F. Heatmap showing expression of ligands and receptors of *Bmp2*, *Ccl24*, *Gas6*, *Lgals9*, *Osm* and *Il17a* in immune population identified in D.

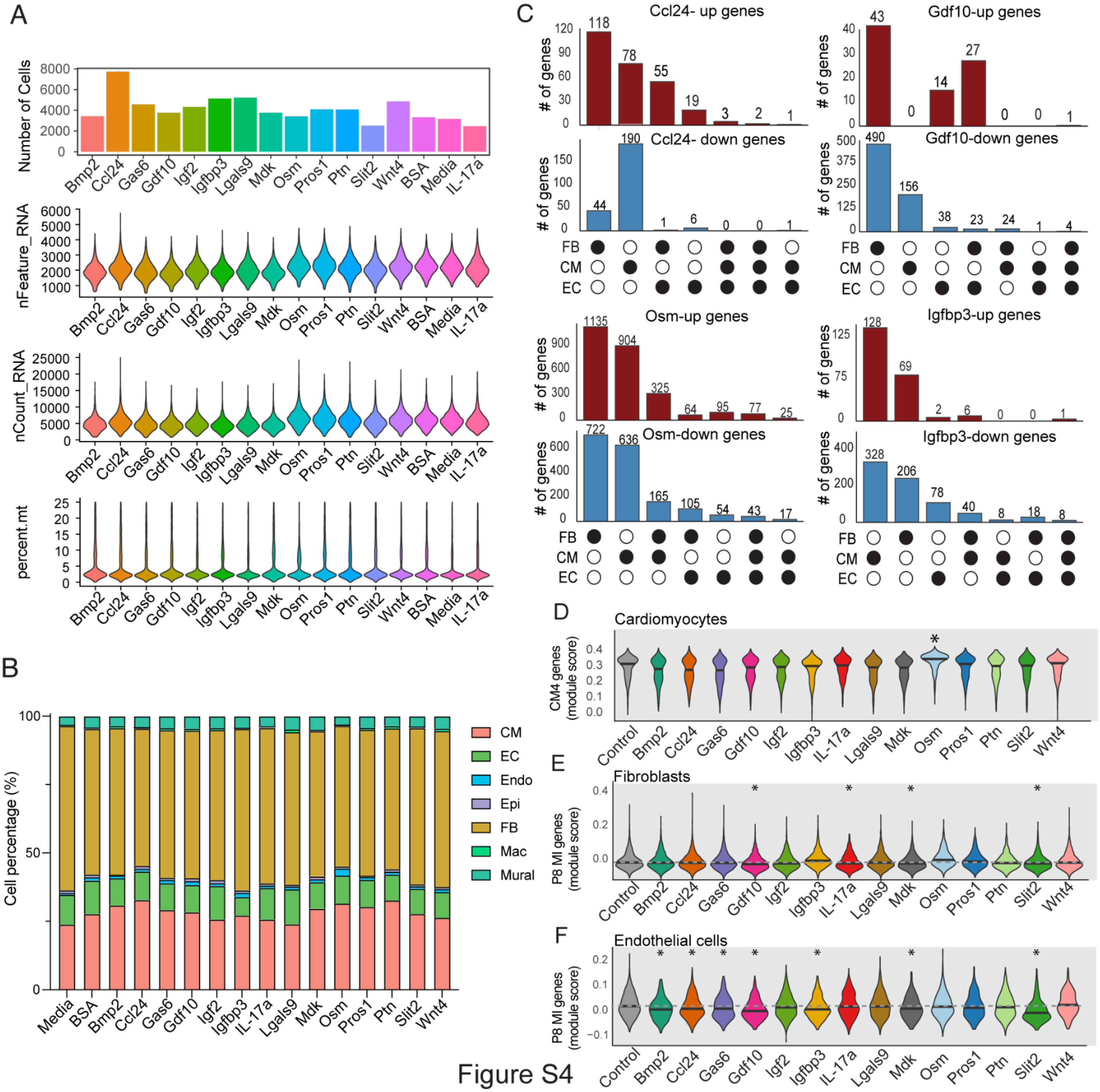

A
Number of Cells
8000
6000
4000
2000
0
Bmp2 Ccl24 Gas6 Gdf10 Igf2 Igfbp3 Lgals9 Mdk Osm Pros1 Ptn Slit2 Wnt4 BSA Media IL-17a
nFeature_RNA
6000
5000
4000
3000
2000
1000
Bmp2 Ccl24 Gas6 Gdf10 Igf2 Igfbp3 Lgals9 Mdk Osm Pros1 Ptn Slit2 Wnt4 BSA Media IL-17a
nCount_RNA
25000
20000
15000
10000
5000
0
Bmp2 Ccl24 Gas6 Gdf10 Igf2 Igfbp3 Lgals9 Mdk Osm Pros1 Ptn Slit2 Wnt4 BSA Media IL-17a
percent.mt
25
20
15
10
5
0
Bmp2 Ccl24 Gas6 Gdf10 Igf2 Igfbp3 Lgals9 Mdk Osm Pros1 Ptn Slit2 Wnt4 BSA Media IL-17a
B
Cell percentage (%)
100
50
0
Media BSA Bmp2 Ccl24 Gas6 Gdf10 Igf2 Igfbp3 IL-17a Lgals9 Mdk Osm Pros1 Ptn Slit2 Wnt4
CM
EC
Endo
Epi
FB
Mac
Mural
C
Ccl24- up genes
# of genes
120 90 60 30 0
118 78 55 19 3 2 1
Ccl24- down genes
# of genes
150 100 50 0
44 190 1 6 0 0 1
FB
CM
EC
Gdf10-up genes
# of genes
40 30 20 10 0
43 0 14 27 0 0 1
Gdf10-down genes
# of genes
500 375 250 125 0
490 156 38 23 24 1 4
FB
CM
EC
Osm-up genes
# of genes
900 600 300 0
1135 904 325 64 95 77 25
Osm-down genes
# of genes
600 400 200 0
722 636 165 105 54 43 17
FB
CM
EC
Igfbp3-up genes
# of genes
125 75 0
128 69 2 6 0 0 1
Igfbp3-down genes
# of genes
400 200 0
328 206 78 40 8 18 8
FB
CM
EC
D
Cardiomyocytes
CM4 genes (module score)
0.4 0.3 0.2 0.1 0.0
*
Control Bmp2 Ccl24 Gas6 Gdf10 Igf2 Igfbp3 IL-17a Lgals9 Mdk Osm Pros1 Ptn Slit2 Wnt4
E
Fibroblasts
P8 MI genes (module score)
0.4 0.2 0.0
* * * *
Control Bmp2 Ccl24 Gas6 Gdf10 Igf2 Igfbp3 IL-17a Lgals9 Mdk Osm Pros1 Ptn Slit2 Wnt4
F
Endothelial cells
P8 MI genes (module score)
0.2 0.1 0.0 −0.1
* * * * * * *
Control Bmp2 Ccl24 Gas6 Gdf10 Igf2 Igfbp3 IL-17a Lgals9 Mdk Osm Pros1 Ptn Slit2 Wnt4


Figure S4

**Figure S4. SCREEM-seq identifies cell type-specific transcriptional responses to regenerative ligands, related to Figure 3.**

A. Mapping statistics of SCREEM-seq showing number of cells and the distribution of gene feature number (nFuture), RNA count number (nCount) and mitochondrial percentage (percent.mt) across cells in each condition.

B. Percentage of each cardiac cell types from each treatment condition.

C. Number of upregulated (red) and downregulated (blue) genes by Ccl24, Osm, Gdf10 and Igfbp3 treatments in each denoted cell type (s) shown below.

D. CM4 gene expression shown in module scores in each ligand protein treated and control (BSA + untreated) condition. $*p < 0.0001$, by Wilcox Rank Sum test.

E. Aggregated expression of genes upregulated by MI specifically in P8 fibroblasts compared to corresponding P1 cells in each ligand protein treated and control (BSA + untreated) condition. $*p < 0.0001$, by Wilcox Rank Sum test.

F. Aggregated expression of genes upregulated by MI specifically in P8 endothelial cells compared to corresponding P1 cells in each ligand protein treated and control (BSA + untreated) condition. $*p < 0.0001$, by Wilcox Rank Sum test.

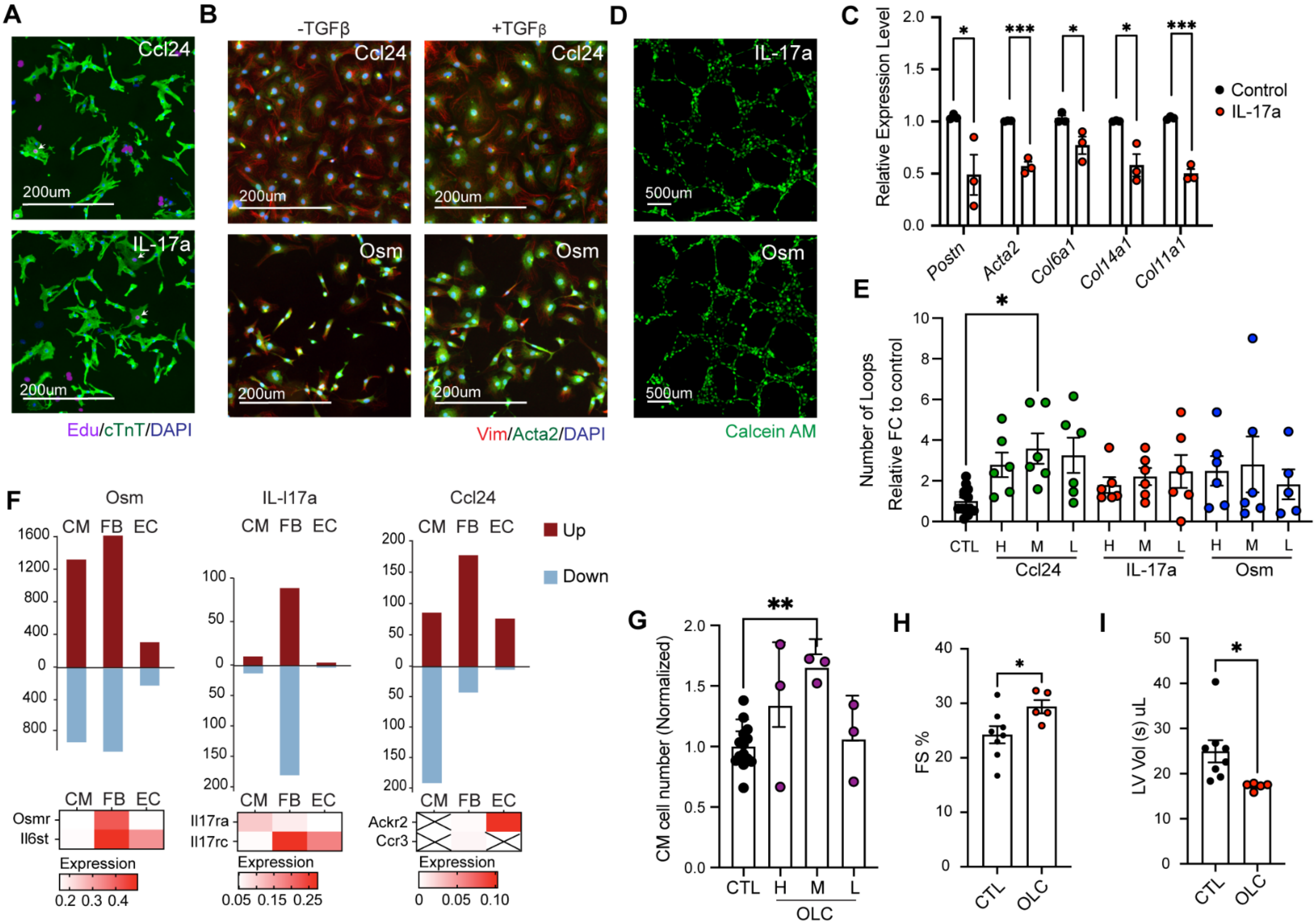

A
Ccl24
200um
IL-17a
200um
Edu/cTnT/DAPI
B
-TGFβ
+TGFβ
Ccl24
200um
Ccl24
200um
Osm
200um
Osm
200um
Vim/Acta2/DAPI
D
IL-17a
500um
Osm
500um
Calcein AM
C
Relative Expression Level
2.0
1.5
1.0
0.5
0.0
*
***
*
*
***
Postn
Acta2
Col6a1
Col14a1
Col11a1
Control
IL-17a
E
Number of Loops
Relative FC to control
10
8
6
4
2
0
*
CTL
H M L
Ccl24
H M L
IL-17a
H M L
Osm
F
Osm
CM FB EC
1600
1200
800
400
0
400
800
CM FB EC
Osmr
Il6st
Expression
0.2 0.3 0.4
IL-I17a
CM FB EC
100
50
0
50
100
150
200
CM FB EC
Il17ra
Il17rc
Expression
0.05 0.15 0.25
Ccl24
CM FB EC
200
150
100
50
0
50
100
150
200
CM FB EC
Ackr2
Ccr3
Expression
0 0.05 0.10
Up
Down
G
CM cell number (Normalized)
2.0
1.5
1.0
0.5
0.0
**
CTL
H M L
OLC
H
FS %
40
30
20
10
0
*
CTL
OLC
I
LV Vol (s) uL
50
40
30
20
10
0
*
CTL
OLC


Figure S5

**Figure S5. Functional validation of regenerative effects of Osm, Ccl24, and IL-17a, related to Figures 4 and 5.**

A. Images of Edu+ cardiomyocytes (marked by cTnT) in Ccl24 and IL-17a treated (medium concentration) groups.

B. Images of myofibroblasts (Acta2+ Vim+) in Ccl24 and IL-17a (medium concentration) treated fibroblasts with and with Tgf-b treatment

C. Relative expression measured by q-PCR of *Postn*, *Acta2*, *Col6a1*, *Col14a1*, and *Col11a1* in primary cardiac fibroblasts treated with BSA (CTL) and IL-17a at medium concentration.

D. Images of tube networks formed by HUVECs in Ccl24 and IL-17a (medium concentration) treatment conditions. Cells are visualized by live cell dye Calcein AM.

E. Number of loops of tube networks in Ccl24, IL-17a and Osm treated human umbilical vein emrbyonic cells (HUVECs) at high (H), medium (M) and low (L) concentrations normalized to BSA treated control (CTL). $*p < 0.05$, by one-way ANOVA. Data are represented as mean ± SEM.

F. Top: Number of upregulated genes (red) and downregulated genes (blue) by Osm, IL-17a and Ccl24 treatments in cardiomyocyte (CM), fibroblasts (FB) and endothelial cells (EC). Bottom: expression of corresponding receptors in CM, FB, and EC.

G. Total cardiomyocyte number in combined Osm, IL-17a and Ccl24 (OLC) treated cells at high (H), medium (M) and low (L) concentrations normalized to BSA treated control (CTL). $*p < 0.05$, one-way ANOVA. Data are represented as mean ± SEM.

H. Fractional shortening (FS) of mice injected with BSA control or combined OLC proteins at 3 weeks after MI at P7 ($n = 8$ for CTL, $n = 5$ for OLC). $*p < 0.05$, by two tailed, student’s t test. Data are represented as mean ± SEM.

I. Left ventricular systolic volume (LV Vol (s)) of mice injected with BSA control or combined OLC proteins at 3 weeks after MI at P7 ($n = 8$ for CTL, $n = 5$ for OLC). $*p < 0.05$, by two tailed, student’s t test. Data are represented as mean ± SEM.

**Table S1. Genes differentially expressed in RZ, BZ and IZ, related to Figure S1.**

Z score transformed gene expression of five clusters of genes identified by K-mean clustering that have spatially distinct expression patterns across RZ, BZ and IZ regions of neonatal hearts after MI. P1 and P8 spatial niches are analyzed together.

**Table S2. Genes upregulated in P1 and P8 BZ compared to RZ, related to Figure S2A.**

Genes are grouped by whether they are upregulated specifically in P1 BZ, P8 BZ or both P1 and P8 BZ.

**Table S3. DEGs by ligand protein treatment in cardiomyocytes (CM), fibroblast (FB) and endothelial cells (EC).**

Log2 fold-change (FC) compared to BSA and untreated control are shown. Positive Log2FC indicates upregulation in ligand protein treatment groups, whereas negative values indicated down regulation. Cutoffs: absolute $|\log_2 \text{ fold change}| > 0.25$ and adjusted p_value (p_val_adj) below 0.05.
